# Molecular basis of chloride recognition in human lysosomal MFSD8/CLN7

**DOI:** 10.64898/2026.12.04.771457

**Authors:** Jiameng Zong, Vikas Navratna, Vikas Tiwari, Ciria C. Hernandez, Bryan D. Fleming, Arvind Kumar, Matthew Greenlee, Anton Simeonov, Shyamal Mosalaganti

## Abstract

Neuronal ceroid lipofuscinoses (NCLs) are a group of rare inherited neurodegenerative diseases collectively known as Batten disease, caused by mutations in the *ceroid lipofuscinosis neuronal* (*CLN*) genes. *CLN7* encodes a lysosomal membrane protein called major facilitator superfamily domain-containing protein 8 (MFSD8). Biallelic variants of MFSD8 cause NCL7, a rare fatal form of NCL with late-infantile and juvenile phenotypes characterized by the loss of neuromuscular coordination, seizures, visual defects, and neurodegeneration. However, the structure and molecular mechanism of MFSD8 function, and the molecular basis of MFSD8 dysfunction that leads to NCL7, remain poorly understood. Here, we determine the structure of human MFSD8 in a luminal-open conformation using single-particle cryo-electron microscopy and identify ion and small-molecule binding sites in MFSD8 using *in silico* docking and molecular dynamics simulations. Furthermore, using structure-guided site-directed mutagenesis and whole-cell automated patch-clamp electrophysiology, we identify amino acids critical for MFSD8 structure and function.

## Introduction

Lysosomes are acidic intracellular organelles that serve as hubs of endocytic membrane trafficking, nutrient-dependent signaling, and macromolecular degradation ^1,2^. Lysosomal function depends on an acidic lumen with a tightly regulated ionic composition and membrane potential ^3–6^. Perturbations to the luminal pH, ionic and metabolite composition, and membrane potential that disrupt lysosomal function commonly manifest as lysosomal storage disorders (LSDs). Neuronal ceroid lipofuscinoses (NCLs; collectively called Batten disease) are a group of rare inherited neurodegenerative LSDs caused by mutations in one of the 13 *ceroid lipofuscinosis neuronal* (*CLN*) genes ^7,8^. NCLs are characterized by the accumulation of autofluorescent ceroid and lipofuscin granules in multiple cell types and tissues, causing severe central nervous system pathologies including vision loss, cognitive decline, motor and speech impairment, seizures, and premature death ^9–14^. Nine of the 13 *CLN* genes encode proteins that localize to lysosomes with diverse roles in membrane trafficking and regulation of lysosomal pH and metabolite homeostasis ^15,16^. Among the *CLN* genes *CLN3* and *CLN7* are the only two that encode integral membrane proteins and are currently classified as atypical major facilitator superfamily (MFS) transporters ^17^. MFS proteins constitute the largest known superfamily of secondary active solute carrier transporters that transport a broad range of substrates across biological membranes, typically through an alternating-access mechanism ^18,19^.

*CLN7* encodes a ubiquitously expressed polytopic membrane protein named major facilitator superfamily domain-containing protein 8 (MFSD8) that localizes to endolysosomal compartments via the N-terminal dileucine-based ([DE]XXXL[IL]) and C-terminal tyrosine-based (YXXΦ) sorting motifs ^20–22^. Dysfunction or loss of MFSD8 has been implicated in lysosomal pH and metabolite homeostasis, defective autophagy, impaired mTOR reactivation, reduced levels of lysosomal luminal proteins, altered cellular levels and secretion of other NCL-associated proteins ^23–25^. A major advance in decoding the function of MFSD8 came from Wang and colleagues, who reported that MFSD8 mediates outwardly rectifying endolysosomal chloride currents that increase under acidic conditions ^26^. They suggested that MFSD8 couples lysosomal Cl⁻ conductance to regulate lysosomal membrane potential, prevent excessive luminal acidification, and promote TRPML1-dependent Ca²⁺ release and lysosomal membrane fusion ^26^. Several MFS proteins harness the electrochemical gradient of a coupled solute to drive substrate translocation ^27,28^. In particular, anion conductance is not unprecedented as the vesicular glutamate transporters (VGLUTs) couple glutamate transport with a channel-like Cl⁻ conductance ^29^. Structures of VGLUT2 revealed a potential Cl⁻ permeation pathway through the central cavity that intersects with the glutamate-binding site, suggesting that substrate transport and anion conductance can be accommodated within the MFS fold ^30^.

Whether MFSD8 conducts Cl⁻ through a continuous noncanonical anion-permeation pore, or whether such a pathway opens transiently during substrate transport or in response to an unidentified intracellular factor remains unknown. Here, we report a 3.3 Å structure of a full-length luminal-open human MFSD8 complexed with a conformation-specific nanobody, determined by single-particle cryogenic electron microscopy (cryo-EM). Using automated whole-cell patch-clamp recordings, we demonstrated that MFSD8-mediated Cl⁻ currents are enhanced at acidic pH and are sensitive to a broad-spectrum chloride channel blocker, 5-nitro-2-(3-phenylpropylamino) benzoic acid (NPPB). By integrating structural analysis, site-directed mutagenesis, whole-cell patch-clamp recordings, molecular dynamics (MD) simulations, and *in silico* docking, we discovered that the Cl⁻ and NPPB binding sites overlap within the central cavity. Furthermore, by mapping disease-associated mutations onto the experimentally determined structure, we discuss how pathogenic substitutions could compromise MFSD8 stability, conformational dynamics, or transport-associated functions.

## Results

### Expression and functional characterization of the recombinant human MFSD8

Full-length recombinant human MFSD8 (hereafter MFSD8) was heterologously expressed in HEK293S GnTI⁻ cells, and Cl⁻ currents were measured using automated whole-cell patch-clamp electrophysiology. Consistent with previous reports, we noticed that cells expressing wild-type MFSD8 with a C-terminal GFP (MFSD8^WT^) produced modestly higher Cl⁻ currents than non-transfected (NT) cells under high-chloride (150 mM) recording conditions at 37°C ^26^ (**Fig. 1a-1c, top panels**). Because MFSD8 localizes to the acidic cellular compartments, we compared whole-cell recordings of cells expressing MFSD8^WT^ at pH 5.8 and pH 7.4. At pH 5.8, cells expressing MFSD8^WT^ exhibited markedly higher raw currents (I) than NT cells (**Fig. 1a, bottom panel**). The total current densities (pA/pF) at +100 mV in cells expressing MFSD8^WT^ were comparable at pHs 7.4 and 5.8. However, the current densities of NT cells were much lower at pH 5.8, thereby improving the relative signal-to-background at pH 5.8 (**Fig. 1b, 1c, bottom panels**). Hence, we performed all subsequent electrophysiology experiments at pH 5.8. It has been previously demonstrated that mutation of leucines in the N-terminal dileucine-based sorting motif in MFSD8 enhances the plasma membrane localization ^22^. To test whether an MFSD8 variant with glycines replacing the leucines in the dileucine-based lysosomal targeting motif (MFSD8^LL/GG^) alters Cl⁻ conductance, we compared raw currents and current densities between the cells expressing MSFD8^WT^ and MFSD8^LL/GG^ and observed no difference (**Supplementary Fig. 1**). Hence, we used MFSD8^WT^, or mutations made in the MFSD8^WT^ expression construct background, for all subsequent electrophysiology experiments.

**Fig. 1:**
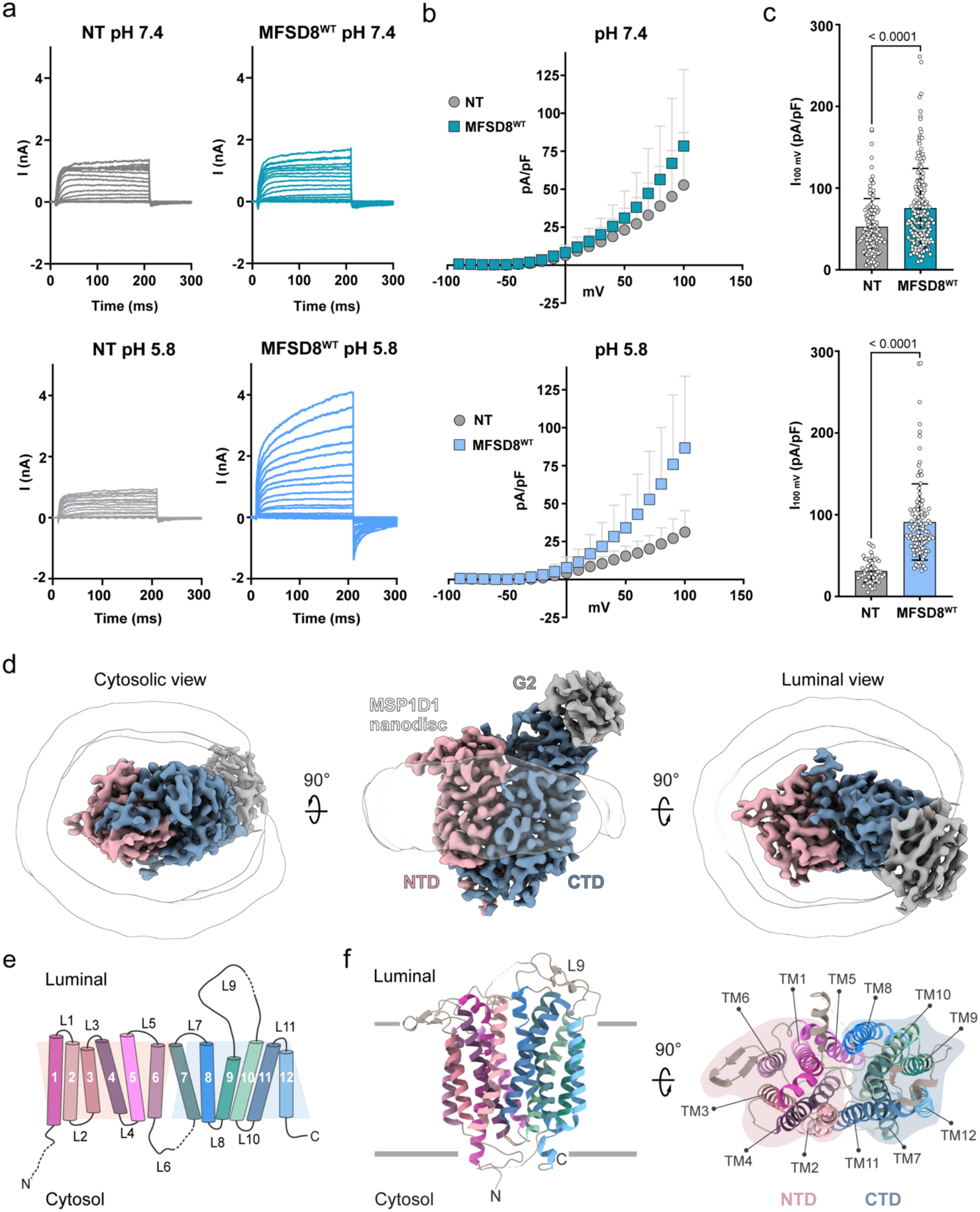
Functional and structural characterization of the human MFSD8. **a.** Comparison of representative whole-cell currents from non-transfected HEK293 GnTI- cells (left) and cells expressing full-length human MFSD8 with a C-terminal GFP tag (MFSD8^WT^, right) at pH 7.4 (top) and pH 5.8 (bottom). Currents were elicited with 200-ms voltage-clamp steps from -90 to +100 mV in 10-mV increments. Raw macroscopic currents were largest in MFSD8^WT^-expressing cells at pH 5.8. **b.** The current-voltage (I-V) relationships at pH 7.4 [top; NT (gray), n = 111; MFSD8^WT^ (teal), n = 168] and pH 5.8 [bottom; NT (gray), n = 50; MFSD8^WT^ (light blue), n = 113]. Current amplitudes were normalized to membrane capacitance and reported as current density (pA/pF). Values are presented as mean ± standard deviation (SD). Current densities in cells expressing MFSD8^WT^ were similar at both pH values, whereas those in NT cells were substantially lower at acidic pH. Only one direction of the error bars is displayed for visualization. **c.** Peak current densities (pA/pF) at 100 mV for NT and MFSD8^WT^ cells at pH 7.4 [top; NT (left, gray), n = 111; MFSD8 (teal, right), n = 168] and at pH 5.8 [bottom; NT (left, gray), n = 50; MFSD8 (teal, right), n = 113]. Bars indicate the mean ± SD, and circles show individual-cell recordings. Statistical significance was assessed using an unpaired t-test with Welch’s correction. *P* values are shown above each comparison. **d.** The Coulomb potential map of MFSD8 reconstituted in the MSP1D1 nanodisc and complexed with the MFSD8-specific nanobody (G2) is shown as viewed from the cytosol (left), plane of the membrane (middle), and lysosomal lumen (right). Densities corresponding to the N-terminal domain (NTD), C-terminal domain (CTD), and G2 are shown in pink, teal, and gray, respectively. The MSP1D1 nanodisc is displayed as a transparent surface. **e.** Membrane topology of MFSD8 depicting the canonical Major Facilitator Superfamily (MFS) fold of the protein, containing 12 transmembrane helices (TMs) shown in distinct colors. The first six N-terminal TMs are arranged in a two-fold pseudo-symmetric manner with the last six C-terminal TMs. The two 6-TM bundles are further arranged as inverted repeats of two 3-TM bundles. **f.** The model of MFSD8 (PDB: 12ZB) built into the cryo-EM map, with TMs colored as in panel **e**, suggests that the luminal loop (L9) hovers over the luminal access, with a portion of L9 wedged between NTD and CTD. Amino acids that could not be modeled in the map are indicated as dashed lines in panels **e** and **f**.

### Purification of MFSD8^WT^ and identification of conformation-specific nanobodies

For large-scale expression of homogeneous MFSD8^WT^ for structural studies, we used baculovirus-mediated transduction of HEK293S GnTI^-^ cells that lack N-acetylglucosaminyltransferase I activity. To identify an ideal detergent for solubilization and purification of MFSD8^WT^, we first performed single-point thermal stability analysis of detergent-solubilized MFSD8^WT^ using fluorescence-detection size-exclusion chromatography (FSEC) in four detergents: DDM, LMNG, GDN, and digitonin ^31^. In all tested detergents, MFSD8 ^WT^ eluted as a monodisperse monomer, with digitonin providing the highest thermal stability (**Supplementary Fig. 2a**). We therefore used digitonin for large-scale purification. MFSD8 is a small membrane protein (57 kDa) embedded entirely within the membrane bilayer without any predicted soluble extramembrane domains (**Fig. 1e**). To improve the sample quality for cryo-EM, we proteolytically removed the GFP tag from the recombinant protein and reconstituted purified tagless-MFSD8^WT^ into MSP1D1 lipid nanodiscs (MFSD8^ND^) ^32^. We discovered that although the homogeneity, yield, and purity of MFSD8^ND^ were good, the 2D class averages did not show well-resolved secondary structure features (**Supplementary Fig. 2b**). We surmised that the addition of an MFSD8-specific protein binder as a fiducial will aid efficient particle alignment and thereby yield high-resolution features in our 2D class averages. Hence, we screened a synthetic humanized nanobody library using MFSD8^ND^ to identify MFSD8 conformation-specific nanobodies ^33^.

We identified several moderate-to-strong MFSD8^ND^ binders and selected the top four candidates (G2, G6, G10, and G12) that showed an absorbance value (A450 = 0.5) that was over ten-fold than the absorbance with empty nanodiscs in the ELISA experiments for further testing (**Supplementary Fig. 3a**). Of these, we were only able to purify G2, G6, and G12 to homogeneity, while G10 precipitated entirely upon purification. In the dynamic light scattering (DLS) experiments, we discovered that G2 and G12 were monodisperse over a wide range of temperatures in and that G2 was the most thermostable (Tm = 63.3 °C) as measured by nano-differential scanning fluorimetry (nanoDSF) (**Supplementary Fig. 3b-d**).

We evaluated MFSD8-G2 complex formation at pH 7.5 using MFSD8^WT^ in digitonin micelles and MFSD8^ND^ using FSEC and observed a clear leftward shift in the elution peak on a Superose 6 Increase 10/300 GL Column for only MFSD8^ND^, suggesting stable complex formation with MFSD8 reconstituted in nanodiscs but not in detergent micelles. We then examined whether this observation is pH-dependent and discovered that at pH 5.5, G2 neither bound to MFSD8 detergent micelle nor to MFSD8^ND^, suggesting that the complex is unstable at pH 5.5 (**Supplementary Fig. 3e, f**). These results indicate that G2 binds only to the conformation of MFSD8 stabilized by nanodisc reconstitution at pH 7.5. Finally, using biolayer interferometry (BLI), we performed equilibrium binding analysis with a one-site specific binding model and observed that the G2 nanobody binds to MFSD8^ND^ with an estimated KD = 251 ± 32.5 nM (**Supplementary Fig. 3g, 3h**). We reconstituted the MFSD8^ND^-G2 nanobody complex (hereafter MFSD8^ND^-G2; see methods), purified the complex by size-exclusion chromatography, and concentrated it to 3 mg/mL for grid preparation and subsequent cryo-EM analysis (**Supplementary Fig. 4a**).

### Structure of MFSD8^ND^-G2

We determined the structure of the MFSD8^ND^-G2 at 3.3 Å (**Fig. 1d, Supplementary Fig. 4, Supplementary Fig. 5, and Supplementary Table 2**). We were able to unambiguously build an atomic model of MFSD8^WT^, with an exception of the following regions in the final model that were either missing or poorly resolved in the Colombe potential map: 1-24 (N-terminus), 246-260 (part of L6), and 390-395 (part of L9) (**Fig. 1e, f, and Supplementary Fig. 5d**). MFSD8 adopts a canonical MFS fold, with 12 transmembrane (TM) helices arranged as two pseudo-symmetric six-helix bundles, comprising an N-terminal domain (NTD; TM1-TM6) and a C-terminal domain (CTD; TM7-TM12), connected by an extended cytosolic loop (L6). Both NTD and CTD are further composed of two inverted repeats of three-helical bundles connected to each other by luminal loops L3 and L9. The third helix of each 3-TM bundle (TM3, TM6, TM9, and TM12) forms the peripheral helices that govern the structural integrity of the protein, while the remaining eight helices line the central solvent accessible cavity of the protein. Physicochemical analysis of MFSD8 shows a clear polarity in the distribution of amino acid charges as we move from the acidic luminal face of the protein to the basic cytosolic face through the neutral hydrophobic TM region (**Fig. 1f and Supplementary Fig. 5e, f**).

In the structure, we noticed that the nanobody G2 was bound to the luminal face of MFSD8 with the MFSD8^ND^-G2 interface comprising of two distinct contact sites, one between the CDRs of G2 and the luminal loop (L9) of MFSD8^WT^ and the other between framework region 2 (FR2) of G2 and the nanodisc (**Supplementary Fig. 6a**). The MFSD8 L9-G2 interface is stabilized by an extensive network of polar hydrogen-bonding, cation-π and hydrophobic π-stacking interactions, between CDR1 (D55 and F59) of G2 and F361 and P362 of L9, CDR2 (D74, D79, and Y81) of G2 and I364, W366, and L369 of L9, and CDR3 (R121, V130, F132, and W134) of G2 and I403, L409, and Y410 of L9. The amino acids in MFSD8 that interact with G2 are also further stabilized by a disulfide bond between C401 and C408 in L9 (**Supplementary Fig. 6b**). The interface between FR2 (G61-R67) of G2 and MSP1D1 of nanodisc could not be resolved unambiguously (**Supplementary Fig. 6c**). The rest of the L9 (370-400), which does not interact with G2, is positioned over the luminal opening of MFSD8 and is stabilized by the interactions (∼3.5-4.0 Å) between amino acids in L9 and the luminal ends of TM1, TM5, and TM8. This L9-TM interface appears to be stabilized by hydrogen bonding and amide-π interactions between N376 of L9 and P62, Q65, and W61 of TM1, CH-π and cation-π interactions between F379, I384, and K388 of L9 and P184 and F192 of TM5, and CH-π and Van der Waals interactions between F379 and L386 of L9 and L307 of TM8 (**Supplementary Fig. 6d**).

### Chloride-binding site and cytosolic constriction in MFSD8

The central cavity in MFSD8 formed by the juxtaposition of NTD and CTD is accessible from the lysosomal lumen but is completely sealed toward the cytosolic side (**Fig. 1d-f**). We observed five to six blobs of well-ordered solvent or ion-like non-protein densities spread within the luminal half of the protein, primarily in the central cavity, which we left unmodelled (**Fig. 2a**, light blue blobs highlighted by a dashed box). Because MFSD8 has been shown to conduct Cl⁻, we used CAVER to analyze our cryo-EM structure to determine whether the experimentally captured conformation has a continuous ion-permissive pathway that could allow translocation of Cl⁻ ^34^. While CAVER identified a clear aqueous vestibule extending from the lysosomal lumen into the central cavity, it did not identify any continuous pathway that traverses the TM region from the luminal to the cytosolic side (**Fig. 2a and Supplementary Fig. 7a,** yellow). As suggested by CAVER, the luminal vestibule ended midway through the TM region with the progression of the channel towards cytosolic side being blocked at the lower leaflet of the bilayer by R153 of TM4 and Y438 of TM10 stabilized by a cation-π interaction (**Fig. 2b**). Cl⁻ conducting proteins commonly contain solvent-accessible vestibules connected to more constricted regions of the permeation pathway to regulate Cl⁻ transport ^35,36^. We therefore leveraged molecular dynamics (MD) simulations to test whether Cl⁻ could access the central cavity from the luminal side, bind at any of the regions where we see unexplained densities in the structure, and then trace an exit path to the cytosolic side. 1 µs MD simulations performed across three independent runs revealed that MFSD8 and the surrounding lysosomal membrane mimic remained stable, as indicated by backbone RMSD, RMSF, and stable area per lipid (APL) in both membrane leaflets, allowing us to generate reliable centroid models for Cl⁻ binding site analysis (**Supplementary Fig. 8a-e**). In all replicates of the G2-free MFSD8 simulations, Cl⁻ entered MFSD8 through the luminal vestibule and reached the central cavity within the first 20 ns (**Supplementary Fig. 8f, g and Supplementary Movie 1**).

**Fig. 2:**
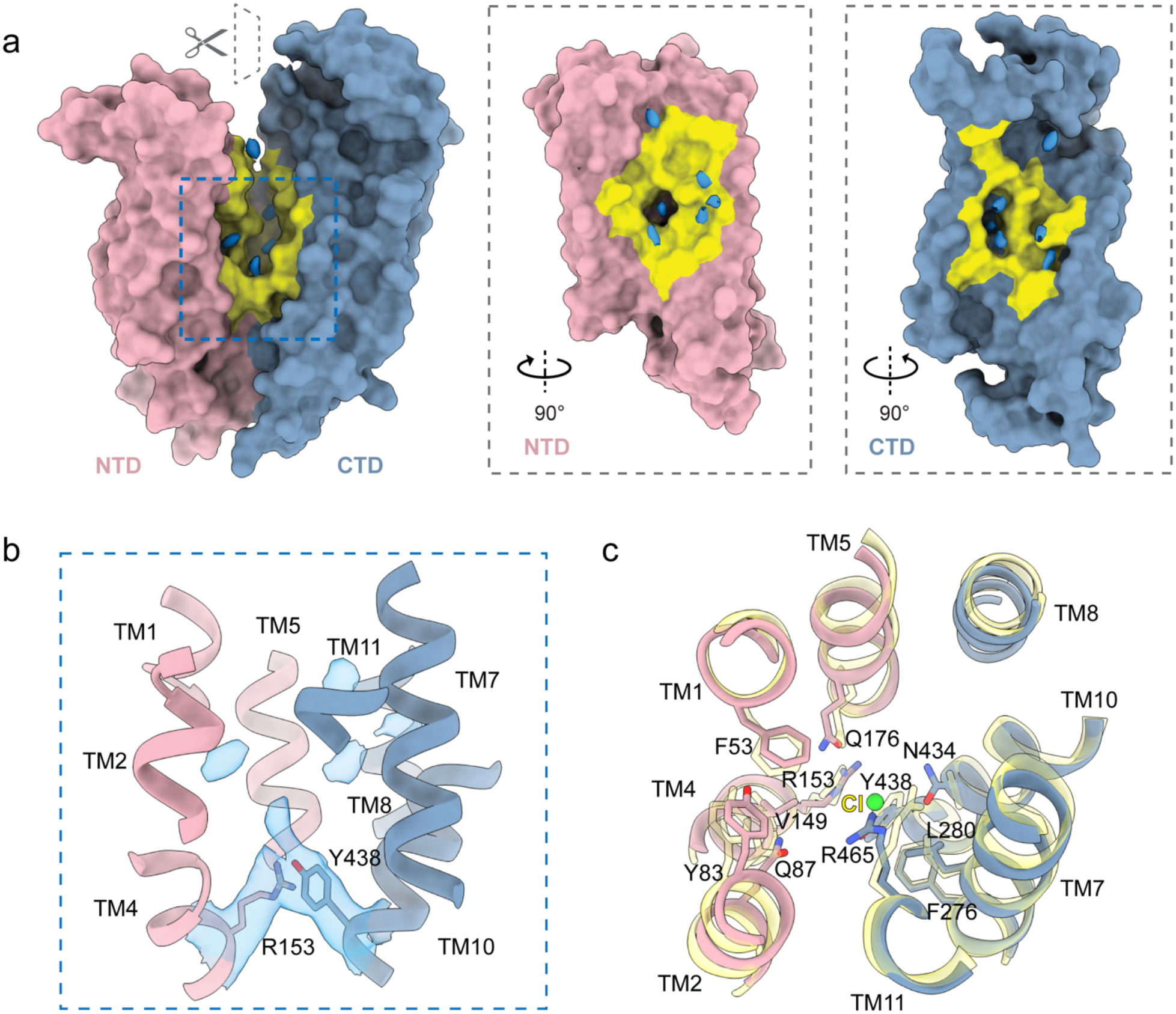
MFSD8 central cavity and the predicted chloride-binding site. **a.** Surface representation of luminal-open MFSD8 showing the presence of unassigned solvent- or ion-like non-protein densities (blue blobs) in the central cavity of MFSD8. TM2, TM11, and L9 are hidden for clarity, and the NTD and CTD are highlighted in pink and teal, respectively. Amino acids from the NTD and CTD that face the central cavity of MFSD8 are highlighted in yellow and were identified using CAVER. The gray insets show rotated views of the central cavity from the NTD and CTD. Unmodeled blobs shown within the central cavity are visible beyond a contour level of 8 σ in the cryo-EM map. **b.** The cartoon representation of the central cavity (dashed blue box) in panel **a** highlights R153 from TM4 and Y438 from TM10, which are stabilized by cation-π interactions at the base of the luminal cleft, obstructing access to the central cavity from the cytosol. **c.** Predicted Cl⁻ binding site in MFSD8 as identified by MD simulations. The centroid model was superimposed onto the experimentally determined MFSD8 structure, with the spatial centroid of the chloride ion from six rounds of MD simulations highlighted as a yellow sphere. Amino acids that form ionic interactions with Cl⁻ in at least five of the six simulations are highlighted in the structure.

Tracking the Cl⁻ progression in recurrent simulations revealed a pathway extending from the luminal entrance toward the cytosolic half of MFSD8, where Cl⁻ sequentially contacted amino acids at the interface of the L9 loop and the luminal halves of TM2 and TM7 facing the luminal vestibule and the lining of the central cavity, before binding within a central cavity formed by amino acids from TM1 (F53), TM2 (Y83 and Q87), TM4 (V149 and R153), TM5 (Q176), TM7 (F276 and L280), TM10 (N434 and Y438), and TM11 (R465) (**Fig. 2c and Supplementary Fig. 8g, h**). By analyzing the duration of Cl⁻ occupancy, the minimum distance between Cl⁻ and amino acids in the luminal vestibule, and contact persistence, we found that Cl⁻ interacted most with Q87, R153, Q176, N434, Y438, and R465 (**Fig. 2c and Supplementary Fig. 9c, d**). Moreover, we observed that these amino acids are all within coordinating distance of two ordered solvent or ion-like densities in our cryo-EM map (**Fig. 2b and Fig. 3d**).

**Fig. 3:**
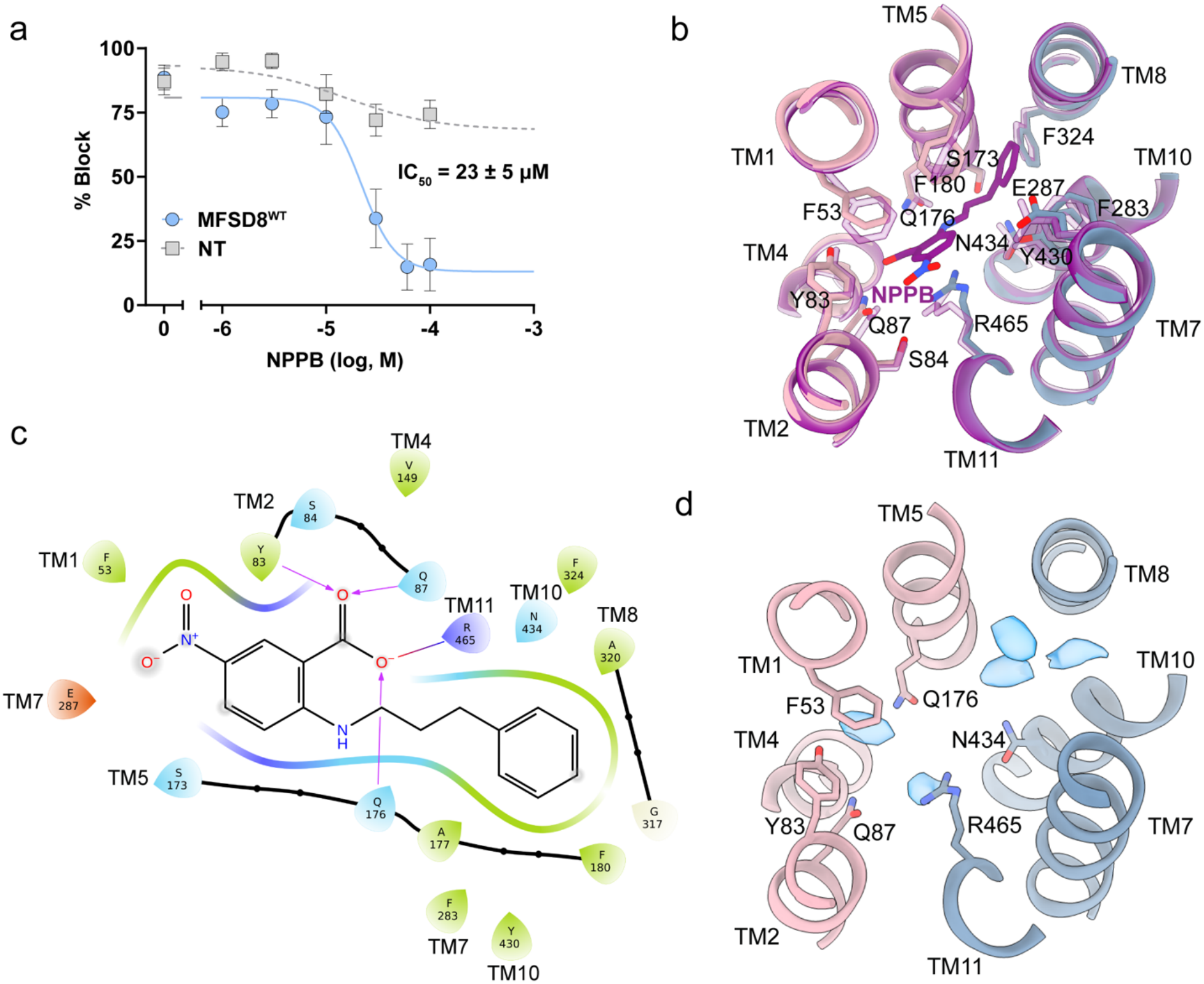
Inhibition of MFSD8 Cl^-^ conductance by NPPB and the predicted NPPB-binding site. **a.** The concentration-response curve for NPPB-mediated inhibition of Cl⁻ conductance in MFSD8^WT^ (blue; n = 17) and NT cells (gray; n = 17) at pH 5.8 suggests that NPPB inhibited MFSD8 Cl^-^ conductance in a concentration-dependent manner, with an IC50 of ∼23 ± 5 μM (n = 17). Data are shown as mean ± SD. **b.** Predicted NPPB binding site identified by molecular docking. The docking-derived model was superimposed onto the experimentally determined MFSD8 structure. Amino acids within <5 Å of the docked stable pose of NPPB (purple) are highlighted in the structure. **c.** Ligand interaction diagram of NPPB docked at the central site of MFSD8. The visualization was generated using Schrödinger Maestro, with hydrogen bonds marked as arrows and the π-cation interaction between NPPB and R465 shown as a red line. The hydrophobic, polar, acidic, and basic amino acids at the NPPB-binding site are colored in green, blue, red, and purple, respectively. Black lines connecting some of the amino acids represent the contiguous polypeptide. **d.** The amino acids common to both predicted Cl⁻ and NPPB-binding sites are highlighted, and unmodeled solvent- or ion-like densities within the luminal cleft are displayed as blue blobs.

Analysis of pore dimensions from the MD trajectories using the Channel Annotation Package (CHAP) identified a constriction near residue pair R153 and Y438, located immediately below the central cavity toward the cytosolic side, as the narrowest point along the Cl⁻ path in MD simulations (**Supplementary Fig. 9a, b)**. In none of our simulations did we observe Cl⁻ passing beyond the R153-Y438 bridge, as the minimum distance between these two amino acids remained below 5 Å throughout the simulations **(Supplementary Fig. 9e**). Consistent with this observation, the distance between the closely opposed R153 and Y438 side chains in the cryo-EM structure is ∼4.4 Å (**Fig. 2b**). Together, our structure and MD analyses indicate that the MFSD8^WT^ conformation we captured permits Cl⁻ access to the cytosolic constriction site but does not contain a continuously accessible Cl⁻ path.

### NPPB-binding site and blocking of Cl⁻ conductance by MFSD8^WT^

Wang et al. demonstrated that Cl⁻ currents measured in MFSD8 were sensitive to inhibition by broad-spectrum chloride channel blockers such as nitro-2-(3-phenylpropylamino) benzoic acid (NPPB) ^26^. We examined the sensitivity of MFSD8^WT^ to NPPB in our whole-cell automated patch-clamp electrophysiology setup and observed up to a 65% reduction in Cl⁻ currents in the cells expressing MFSD8^WT^ in a concentration-dependent manner, with an IC50 of ∼23 µM (**Fig. 3a**). We next asked whether NPPB interacts with the same site as Cl⁻ in the central cavity. *In silico* docking positioned NPPB within the MFSD8 central pocket, with the nitrobenzoate moiety of NPPB sits within the Cl⁻-binding region identified by MD analysis. The phenyl propylamine moiety of NPPB extended into a broader region of the cavity and formed contacts with amino acids from TM5 (S173 and F180), TM7 (F283 and E287), TM8 (A320 and F324), and TM10 (Y430) (**Fig. 3b, c**).

Incidentally, three of the ordered solvent or ion-like densities in our cryo-EM map overlap with this site containing the docked phenyl propylamine of NPPB (**Fig. 3d**). Comparison of the Cl⁻-binding site identified by MD simulations and the NPPB site identified by docking suggests that the amino acids F53, Y83, Q87, Q176, N434, and R465 are common to both sites (**Fig. 3d**). Notably, docked NPPB does not interact with the R153-Y438 pair which blocks the Cl⁻ path. In addition to being in close proximity with Cl⁻ recurrently and persistently during MD simulations, Q87 and Q176 position their polar side-chain amide groups toward the electronegative oxygen and nitrogen atoms of the docked NPPB, whereas the side chain of R465 is positioned to form a cation-π interaction with the aromatic ring of its nitrobenzoate moiety. Thus, we mutated Q87, Q176, and R465 to understand their role in Cl⁻ conductance and NPPB modulation of MFSD8.

### Effects of mutations in the central cavity on MFSD8-mediated Cl⁻ current and NPPB modulation

Based on our analysis of the cryo-EM structure, MD simulations, and NPPB docking, we introduced Q87A, Q176A, and R465Q mutations into the MFSD8^WT^ expression construct background. We chose alanine substitutions at Q87 and Q176 to perturb their predicted Van der Waals contacts with Cl⁻ and hydrogen-bonding interactions with the nitrobenzoate of NPPB. We chose a glutamine substitution at R465 to assess the impact of replacing a positively charged side chain with a polar uncharged side chain on the ionic interactions of Cl⁻ and the cation-π interaction of nitrobenzoate of NPPB with R465 (**Supplementary Fig. 10c**). Additionally, R465Q is also a recurrent disease-associated MFSD8 variant reported in patients with CLN7 disease ^37–39^. After confirming that all three variants were expressed at levels similar to MFSD8^WT^ by FSEC analysis, we examined Cl⁻ currents and NPPB modulation using automated whole-cell patch-clamp recordings at pH 5.8 (**Supplementary Fig. 10a**, **b**, and **Fig. 3**). Current-voltage relationships and peak current densities at +100 mV (I_100mV_) showed that there was only a mild decrease in current densities in all three mutants relative to MFSD8^WT^ (**Fig. 4a, b**). We next analyzed the activation/deactivation kinetics of the mutants and observed that Q176A and R465Q had an increased activation time constant (tau activation) relative to WT MFSD8, indicating slower current activation, whereas Q87A did not significantly alter activation kinetics (**Fig. 4c**). In contrast, none of the tested mutants altered the deactivation time constant (tau deactivation) (**Fig. 4d**). Application of 20 μM NPPB caused up to a 65% reduction in Cl⁻ currents in MFSD8^WT^ (**Fig. 3a and 4e**). R465Q and Q87A mutations mildly altered the NPPB-blocking efficiency (∼58-66%), while Q176A decreased the NPPB blocking of Cl⁻ currents significantly by up to 35% (**Fig. 4e**). Notably, in the presence of NPPB, tau activation converged to a similar slowed value (∼0.12 s) across WT and all three mutants, while the tau deactivation remained unaffected (∼0.06 s) (**Fig. 4f, g**). These results suggest that none of the three amino acid substitutions in the predicted overlapping Cl⁻ and NPPB sites significantly influenced Cl⁻ conductance in MFSD8. However, NPPB blocking of MFSD8 Cl⁻ conductance varied, with Q176A causing the most pronounced effect. The selective effect of Q176A on NPPB inhibition is consistent with the docked NPPB pose, in which Q176 is the closest residue to NPPB and forms a hydrogen bond with the hydroxyl group on NPPB (**Fig. 3b, c**).

**Fig. 4:**
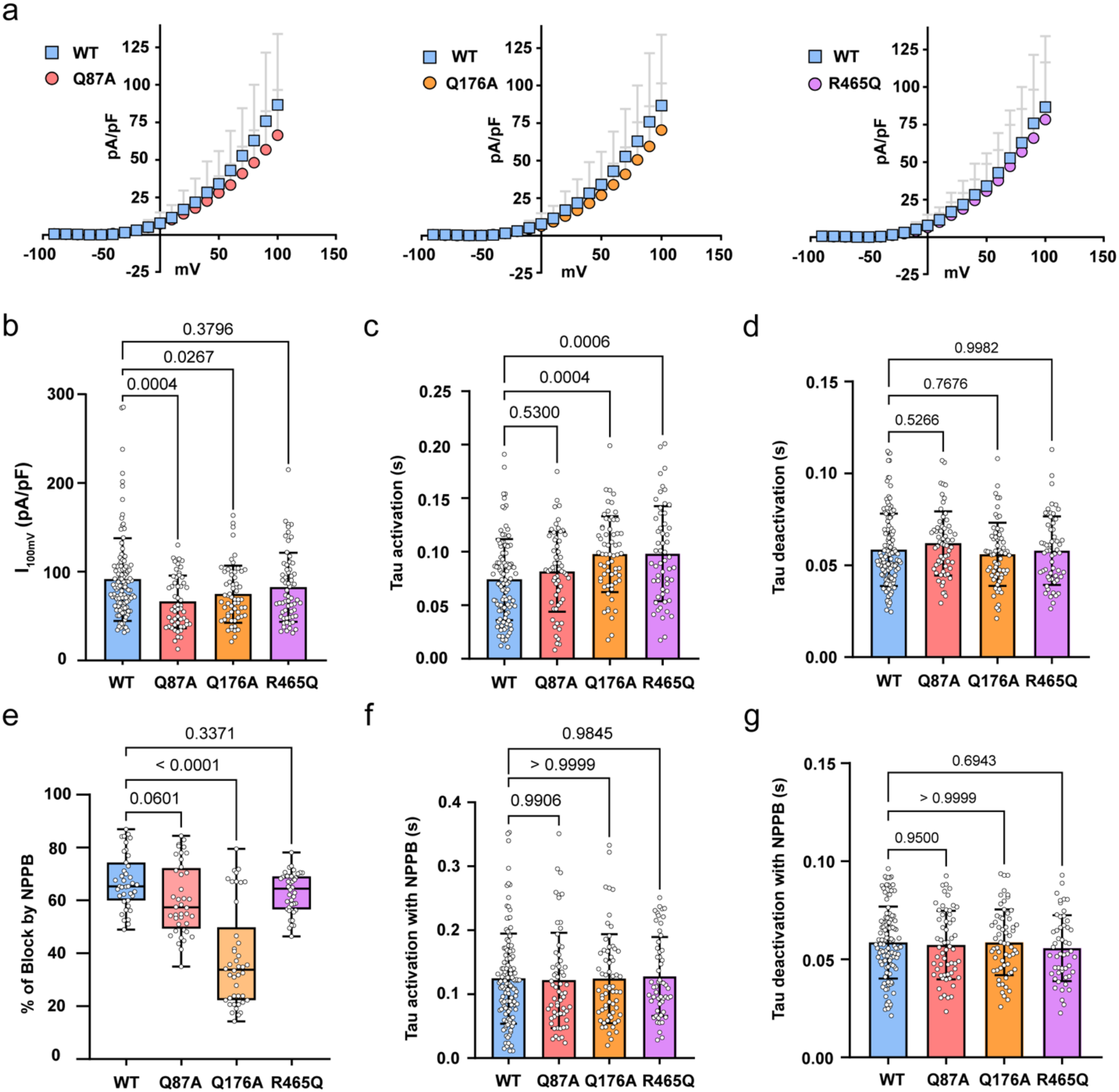
Effects of mutations in the central site of MFSD8 on Cl^⁻^ conductance and NPPB sensitivity. **a.** The current-voltage (I-V) relationships of the Q87A, Q176A, and R465Q mutants show slightly lower current densities than MFSD8^WT^ at pH 5.8. Recordings were obtained from transfected cells (MFSD8^WT^, n = 113; Q87A, n = 55; Q176A, n = 59; R465Q, n = 62) using voltage-clamp steps from -90 to 100 mV in 10 mV increments. Data are represented as mean ± SD. **b.** Maximal current densities (pA/pF) at 100 mV for WT and mutants of MFSD8 at pH 5.8 (MFSD8^WT^, n = 113; Q87A, n = 55; Q176A, n =59; R465Q, n = 62). Data are represented as mean ± SD. Recordings from individual cells are shown as circles. Statistical significance was assessed by comparing WT with each mutant using a one-way ANOVA with Dunnett’s multiple comparisons test. The exact *P* values are indicated above each comparison. **c.** A comparison of the activation time constants (τ) of WT and mutants of MFSD8 at pH 5.8 (MFSD8^WT^, n = 104; Q87A, n = 59; Q176A, n = 63; R465Q, n = 55) suggests a slower activation in mutants, especially Q176A and R465Q. Data are represented as mean ± SD. Recordings from individual cells are shown as circles. Statistical significance was assessed by comparing WT with each mutant using a one-way ANOVA with Dunnett’s multiple comparisons test. The exact *P* values are indicated above each comparison. **d.** A comparison of the deactivation time constants (τ) of WT and mutants of MFSD8 at pH 5.8 (MFSD8^WT^, n = 120; Q87A, n = 62; Q176A, n = 63; R465Q, n = 56) suggests that the mutations have little effect on the deactivation rate. Data are represented as mean ± SD. Recordings from individual cells are shown as circles. Statistical significance was assessed by comparing WT with each mutant using a one-way ANOVA with Dunnett’s multiple comparisons test. The exact *P* values are indicated above each comparison. **e.** Percentage inhibition for MFSD8^WT^ and mutants by 20 μM NPPB at pH 5.8 (MFSD8^WT^, n = 39; Q87A, n = 40; Q176A, n = 42; R465Q, n = 42). Data are represented as mean ± SD. Recordings from individual cells are shown as circles. Statistical significance was assessed by comparing WT with each mutant using a one-way ANOVA with Dunnett’s multiple comparisons test. The exact *P* values are indicated above each comparison. **f.** Activation time constants for MFSD8^WT^ and mutants in the presence of 20 μM NPPB at pH 5.8 (MFSD8^WT^, n = 123; Q87A, n = 62; Q176A, n = 63; R465Q, n = 55). Data are represented as mean ± SD. Recordings from individual cells are shown as circles. Statistical significance was assessed by comparing WT with each mutant using a one-way ANOVA with Dunnett’s multiple comparisons test. The exact *P* values are indicated above each comparison. **g.** Deactivation time constants (τ) for MFSD8^WT^ and mutants in the presence of 20 μM NPPB at pH 5.8 (MFSD8^WT^, n = 106; Q87A, n = 58; Q176A, n = 61; R465Q, n = 51). Data are represented as mean ± SD. Recordings from individual cells are shown as circles. Statistical significance was assessed by comparing WT with each mutant using a one-way ANOVA with Dunnett’s multiple comparisons test. The exact *P* values are indicated above each comparison.

### Structural mapping of disease-associated MFSD8 mutations

To investigate the structural basis of disease-associated MFSD8 variants, we selected eight relatively frequent missense mutations listed in the NCL Disease Mutation and Patient Database of the University College London ^37,38,40–43^ (**Fig. 5**). Analysis of the evolutionary sequence conservation using ConSurf showed that all 8 amino acids are highly conserved, suggesting their significance to MFSD8 structure and/or function ^44^. Previous studies show that most pathogenic missense mutations retain lysosomal localization, suggesting that their deleterious effects may be due to impaired protein function rather than defective lysosomal trafficking ^20,21,26^. To assess the potential impact of these eight substitutions on the conformation of their local environment, we modeled mutant side chains using FoldX and mapped them onto the WT MFSD8 structure ^45^ (**Fig. 5b**). The selected substitutions fall broadly into three regions of MFSD8 – the central site, the cytoplasmic gate, and the L9-TM interface.

**Fig. 5:**
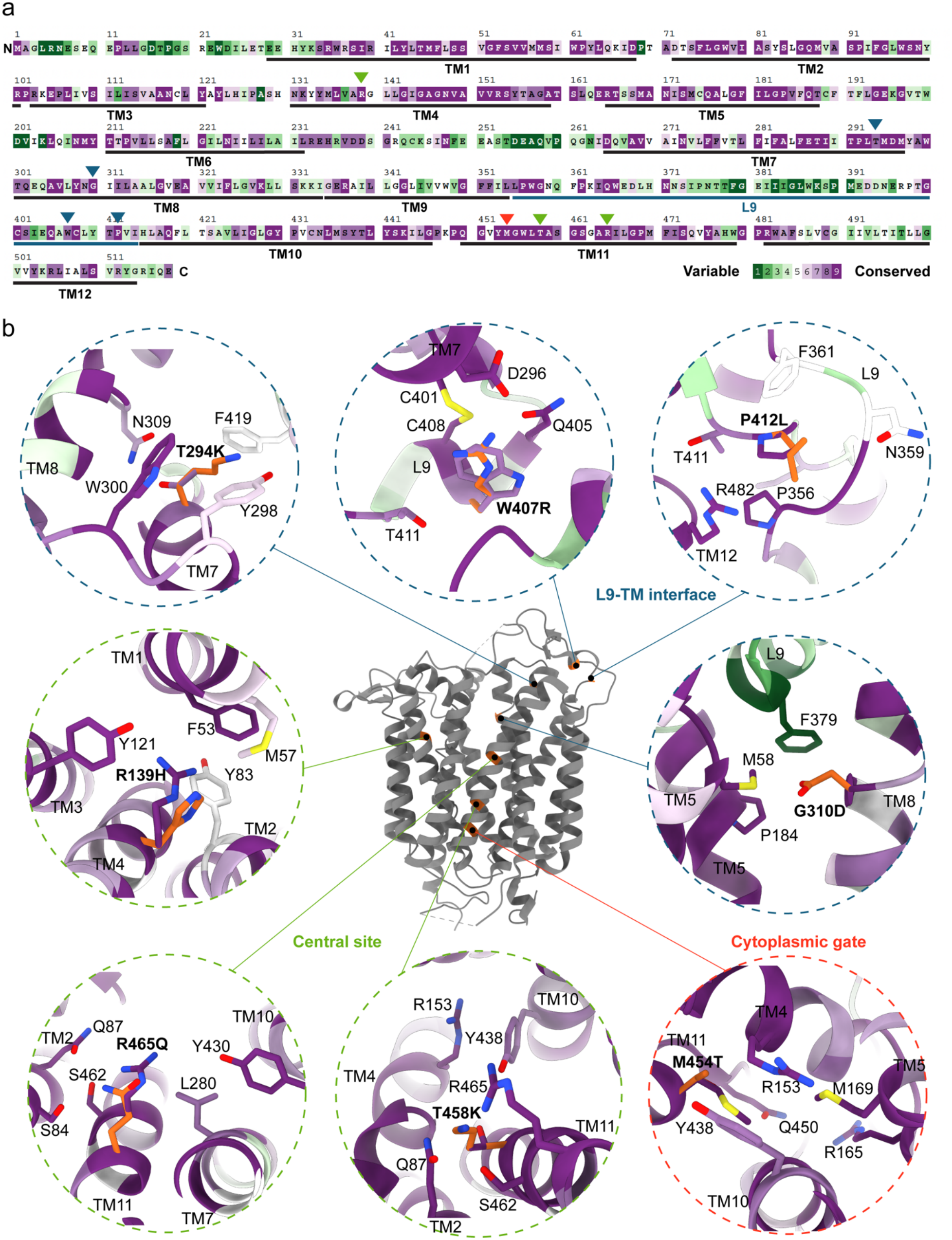
Molecular basis for *ceroid lipofuscinosis neuronal* 7 (CLN7) mutation-induced MFSD8 dysfunction. **a.** Evolutionary sequence conservation of MFSD8, with amino acids colored according to the conservation scores from the ConSurf web server. 12 transmembrane helices and loop 9 are underlined, and the positions of the selected missense MFSD8 mutations are indicated by triangles on the sequence. **b.** CLN7 disease-causing mutations mapped onto the structure of MFSD8. The circular insets highlight the local amino acid environment around the selected pathogenic mutants highlighted by triangles in panel **a**. The WT MFSD8 is colored according to the amino acid conservation scores from the ConSurf web server, and the mutant side chains at the site of mutation are shown as orange sticks. The side chain orientations of the mutants were modeled using the FoldX web server, with the cryo-EM structure of MFSD8 as the starting model. Based on their positions on the structure, we grouped the mutants into L9-TM interface, central site, and cytoplasmic gate mutations.

The central site mutations are R465Q, T458K, and R139H, with R465 and T458 directly facing the binding sites of Cl⁻ and NPPB’s nitrobenzoate group, as identified in this study. R465Q preserves hydrogen-bonding capability but eliminates the positive charge of the arginine side chain, thereby altering the local electrostatic environment that may stabilize Cl⁻ within the central cavity. However, we did not observe any conspicuous effect of the R465Q mutation on expression, Cl⁻ currents, or inhibition of Cl⁻ conductance in MFSD8, suggesting that R465 may be more critical for substrate binding and that other charged residues in the Cl⁻ binding site rescue the effects of its substitution on Cl⁻ conductance. R139 lies in a pocket formed by F53, M57, Y83, and Y121, toward the luminal periphery of the central site, which is rich in aromatic amino acids. An R139H substitution alters the pocket’s charge distribution and hydrogen-bonding geometry and increases the propensity for hydrophobic interactions between the histidine ring and the luminal ends of TM1 and TM2. These modifications could impact the movement of TM1 and TM2 during the luminal-open to luminal-occluded transition. This site has also been identified as an allosteric Cl⁻ binding site in VGLUT2, and mutation of this arginine to alanine was shown to remove the requirement for Cl⁻ in activating VGLUT2 ^30^. T458 lies at the base of the central cavity near the R153-Y438 cytoplasmic constriction. A lysine at this site introduces a long, positively charged side chain into a polar environment containing Q87, S462, and R465, potentially altering local amino acid packing, the electrostatic landscape of the Cl⁻ binding site, and the stability of the hydrophobic cytoplasmic gate. M454 lies at the center of the predicted MFSD8 cytoplasmic gate, stabilizing both the R153-Y438 and R165-Q450 pairs, alongside M169. Substituting methionine with the smaller, more polar threonine may perturb this network of hydrophobic interactions and introduce additional hydrogen bonding, potentially altering cytoplasmic gate stability and conformational coupling between NTD and CTD.

Mutations at the L9-TM interface are either near the interface between the base of L9 and the luminal end of CTD (T294K, W407R, and P412L) or near the interface between L9 and the cleft formed by TM5 of NTD and TM8 of CTD (G310D). In the cryo-EM structure, G310 lies in a region of TM8 that interacts with amino acids 375-385 of L9 via a network of hydrophobic interactions, which we believe are crucial for stabilization of the luminal-open conformation. Introducing a negative charge in this nonpolar region via aspartate could perturb helical packing and interfere with L9 positioning. W407 and P412 are located at the base of L9 near the G2-MFSD8 interface but face the luminal face of CTD. W407 lies in a packed polar local environment containing C401, Q405, C408, D296, and T411. Substitution with arginine removes the bulky aromatic side chain and introduces a positively charged group disrupting the local hydrophobic packing with a potential to destabilize C401-C408 disulfide and thereby the conformation of L9. In the cryo-EM structure, P412 is stabilized by hydrophobic stacking interactions with P356 and F361, which flank the pyrrolidine ring of P412. P412L could reorganize the packing in this region, thereby destabilizing the base of L9 loop, the C401-C408 disulfide, and the conformation of the L9 loop in the luminal-open state. T294K is the most frequently observed missense variant in the compiled CLN7 disease-allele dataset. T294 sits between the luminal ends of TM7 and TM8 facing a hydrophobic pocket made by Y298, W300, and F419. T294K replaces a small polar residue with a substantially larger, positively charged side chain introducing steric constraints while modifying the charge distribution in the pocket. These modifications could impact the luminal-open to luminal-occluded transition, because the luminal end of TM7, where T294 sits, moves toward TM1/TM2 in the occluded state.

## Discussion

MFSD8 is a lysosomal membrane protein implicated in a rare inherited lysosomal storage disorder within the Batten disease family, characterized by neurological dysfunction, including cognitive disabilities, motor impairment, and vision loss ^8^. However, the molecular function and exact physiological role of MFSD8, and how pathogenic mutations in MFSD8 cause Batten disease, remain poorly understood. Wang and colleagues suggested that MFSD8 is an organellar chloride channel that regulates lysosomal Ca^2+^ signaling and homeostasis, and that a calcium-activated chloride channel TTYH3 works synergistically with MFSD8 or partially compensates for the loss of MFSD8 to maintain lysosomal function ^26,46^. Their studies indicate that maintaining lysosomal Cl⁻ levels, either by rescuing MFSD8 activity or through a compensatory Cl⁻ pathway, may represent a potential therapeutic strategy for MFSD8-mediated Batten disease. In this study, we integrate single-particle cryo-EM, MD simulations, molecular docking, site-directed mutagenesis, and automated whole-cell patch-clamp electrophysiology to identify potential sites in MFSD8 for the binding of Cl⁻- and the modulator of chloride channel activity, NPPB.

### Luminal-open conformation of MFSD8

MFSD8 adopts a classic 12-TM MFS fold architecture, where helices in one 6-TM half-domain move relative to the other half-domain to regulate solvent accessibility of the central cavity from either side of the membrane bilayer, thereby mediating transport ^19,47^. Although the overall architecture of MFS proteins is similar, the vast differences in protein sequence, secondary structure of the extramembrane regions, and cellular localization allow different members of the MFS family to transport a diverse set of substrates. Given the canonical MFS fold and the pathological accumulation of storage material in lysosomes in patients with MFSD8 mutations, it is reasonable to speculate that MFSD8 transports a lysosomal metabolite. We surmised that identifying the closest structural homologs of MFSD8 among the nearly 50 reported structures of unique mammalian transporters that adopt an MFS fold would provide us with insights into the amino acid composition conserved at the active site of similar proteins and perhaps potential substrates of MFSD8. However, a structure-based homology search of known structures using the Foldseek server resulted in hits with sequence identity of <18% across the phylogenetic kingdom, with human MFSD10 and VMAT2 as top hits, suggesting that there are no close homologs of MFSD8 ^48^. MFSD10 is a plasma membrane organic anion transporter, and VMAT2 is a synaptic vesicular monoamine transporter ^49,50^. Of these, VMAT2 has experimentally determined structures available in multiple conformations ^49,51,52^. Moreover, like MFSD8, VMAT2 localizes to the intracellular acidic compartments ^49,51,52^. Thus, we compared the known structures of VMAT2 with the cryo-EM structure of MFSD8, which revealed that our MFSD8 structure represents a luminal-open conformation (**Fig. 1 and Supplementary Fig. 11a**). In MFS transporters, conformational transition from open to occluded is often marked by subtle movement of helices TM1, TM2, TM7, and TM8 towards each other around the central cavity. The position of the luminal ends of TM1, TM2, and TM7 in our structure indicates that the central cavity is open to the lumen (**Fig. 1 and Supplementary Fig. 11a**).

The cryo-EM structure of MFSD8^ND^-G2 complex also revealed that interaction with the CDRs of G2 positions the L9 of MFSD8 over the luminal face (**Fig. 1 and Supplementary Fig. 6**). To delineate whether this conformation of L9 and its interactions at the L9-TM interface are induced by G2, we analyzed the conformational dynamics of L9 in three different contexts – the MFSD8-G2 complex structure, the G2-free MFSD8 structure, and the AlphaFold predicted model of MFSD8 (AF-MFSD8) (**Supplementary Fig. 12g-l**). Population-weighted occupancy analysis from MD simulations showed that L9 is most dynamic in AF-MFSD8, with the highest-occupancy cluster showing L9 protruding into the luminal space rather than being wedged between the NTD and CTD (**Supplementary Fig. 12g-i**). While the interactions between the base of L9 and the luminal face of the CTD remain fairly similar across all simulations, we notice that residues 370-390 of L9 form more interactions with the luminal ends of TM1 (W61), TM5 (T188 and F192), and TM8 (E303 and V306) in simulations with both the MFSD8-G2 complex structure and the G2-free MFSD8 model (**Supplementary Fig. 12g-l**). In MFS transporters, the luminal ends of these TMs move closer to the central cavity to form an occluded state. Thus, this conformation of L9 may be observed only in the luminal-open state of the transporter. Because we also found that G2 does not bind to MFSD8 in detergent micelles or at low pH, we suggest that this is an endogenous conformation of L9 in luminal-open MFSD8, stabilized by nanodisc reconstitution at pH 7.5 (**Supplementary Fig. 3** and 6). We noticed that the conformation of L9 in the cryo-EM structure most closely matches the highest-occupancy cluster of L9 in the simulations done with G2-free MFSD8 model, suggesting that this conformation of L9 is not induced by binding of G2 to MFSD8 (**Supplementary Fig. 6d**). In five out of the six replicates of simulations done with MFSD8 structure, Cl⁻ enters the channel within 200ns, and in all six of the simulations the binding site and the percentage persistence of the amino acid contacts that Cl⁻ makes remain similar with or without G2 (**Supplementary Fig. 8f**, 8g, 9b, 12m, 12n). Conversely, across all three replicates of the AF-MFSD8 simulations, Cl⁻ binding is inconsistent, as shown by the percentage persistence of the amino acid contacts that Cl⁻ makes throughout the simulations (**Supplementary Fig. 12o, 12p**). Taken together, it appears that the conformational dynamics of the L9 loop in all our MD simulations coincide with the binding of Cl⁻, with L9 being less dynamic when Cl⁻ is bound.

### Central site of MFSD8

By combining our observations from the cryo-EM structure, MD simulations, and molecular docking, we identified potential binding pockets for Cl⁻ and NPPB in the luminal-open conformation of MFSD8 (**Fig. 2, Supplementary Fig. 8, and Supplementary Fig. 9**). Next, we compared these sites with the active sites of the closest structural homologs, MFSD10 and VMAT2 ^49,50^. By superposing the citrate-binding pocket of MFSD10 and the serotonin-binding pocket of VMAT2 on the central site of MFSD8, we discovered that they entirely spatially overlap with the predicted Cl⁻ and NPPB binding sites identified by MD simulations and molecular docking experiments (**Supplementary Fig. 13 a-c**). While the overall architecture of this site is similar in all three proteins, the amino acid composition and charge distribution in this pocket in MFSD8 are identical to those in MFSD10 but not in VMAT2 (**Supplementary Fig. 13 a-d**). The sequence identity and similarity between MFSD8 and MFSD10 pockets are 57% and 71%, respectively, whereas the corresponding values between MFSD8 and VMAT2 pockets are <15%. A conspicuous difference is that the serotonin-binding site of VMAT2 is relatively negatively charged, whereas the charge distribution in the central site of MFSD8 and MFSD10 is relatively neutral to positive. Despite this high sequence and charge similarity at the central sites of MFSD8 and MFSD10, differences in sequence composition may govern differential ligand specificity.

The amino acids Q176, A320, N434, and T458 at the central site of MFSD8 are occupied by F184, M319, V377, and R401 in MFSD10. Of these, Q176 and T458 face the site where Cl⁻ and the nitrobenzoate moiety of NPPB are predicted to bind, while A320 and N434 are located within the predicted site for the phenyl propylamine of NPPB. Q176 and N434 in MFSD8 are both uncharged amino acids with polar amide side chains, whereas F184 and V377 in MFSD10 are uncharged but nonpolar and hydrophobic, suggesting that the MFSD8 central site is more hydrophilic. In fact, we observe at least five ordered solvent or ion-like non-protein densities at this site in the cryo-EM map of MFSD8 (**Fig. 3d**). However, the precise identity of these molecules bound endogenously to MFSD8^WT^ during our purification remains unknown. Additionally, bulky amino acids (M319 and R401) lining the central site of MFSD10 are replaced by A320 and T458 in MFSD8, suggesting that the MFSD8 central site is relatively more spacious than that of MFSD10 and could potentially accommodate larger ligands. Based on these structural comparisons, we believe the central site of MFSD8 is conducive to accommodating large anionic molecules.

Consistent with these observations from central site comparisons, the Q176A mutation in our electrophysiology experiments delayed the activation of Cl⁻ conductance in MFSD8 and significantly reduced the efficiency of NPPB in blocking the currents (**Fig. 4c, e**). Overall, the effects of all three mutations - Q87A, Q176A, and R465Q - on Cl⁻ conductance were not pronounced (**Fig. 4a-d**). In addition to these three amino acids, Y83 in TM2 is situated just above Q87, facing the Cl⁻ site. Perhaps Y83 complements the effects of these mutations, keeping the Cl⁻-binding intact (**Fig. 2c**). Similarly, the nitrobenzoate moiety of NPPB in the docked pose is stabilized by interactions of the ring with F53, Y83, and R465, while Y83 and Q87 interact with the electronegative oxygen groups (**Fig. 3b**). As a result of these extensive interactions, the effect of mutations Q87A and R465Q on NPPB inhibition are not drastic (**Fig. 4e-g and Supplementary Fig. 10b**). Q176 is positioned to interact not only with the electronegative oxygen groups of the nitrobenzoate moiety but also with the nitrogen of the phenyl propylamine of NPPB, thus causing a pronounced reduction in percentage inhibition when substituted with an alanine (**Fig. 4e**). At baseline, Q176A and R465Q display nearly identical slowing of **τ**activation (∼0.10 s) that is higher than WT and Q87A. Upon NPPB application, both Q176A and R465Q reach the same slowed **τ**activation as WT and Q87A (∼0.12 s) (**Fig. 4c-g**). The smaller relative change in **τ**activation for Q176A and R465Q reflects their already elevated baseline due to mutagenesis rather than a loss of kinetic modulation by NPPB. Because R465Q retains full WT-like steady-state inhibition while Q176A loses roughly half of its sensitivity to NPPB, it is likely that Q176 plays a crucial role in binding of NPPB or coupling the binding to steady-state current inhibition. Further mutational studies of the central Cl⁻ and NPPB binding sites are needed to unambiguously identify the amino acids crucial for the molecular function of MFSD8.

### Gating residues in MFSD8

In the cryo-EM structure, we noticed that the path of luminal vestibule beyond the central site was blocked towards the cytosolic half of the protein by the juxtaposition of cytosolic halves of TM4 and TM10 brought together by a cation-π interaction between R153 (TM4) and Y438 (TM10) (**Fig. 2b**). Analysis of the mean radius of the pore in the time-averaged pore pathway calculated by MD simulations corroborated this observation and showed that these two amino acids remained <5 Å from each other, and within the non-covalent interaction distance from Cl⁻ through the simulations (**Supplementary Fig. 8h and Supplementary Fig. 9**). In addition, across all our simulations of the G2-free MFSD8 and MFSD8-G2 complex, we also noticed that Cl⁻ spontaneously binds to the central site from the luminal side and hovers there for the remaining trajectory of simulations, suggesting that there is no suitable exit channel for Cl⁻ to traverse to the cytosolic side (**Supplementary Fig. 8 and Supplementary Movie 1**).

In MFS transporters that are closed to the cytosol, access to the central site from the cytoplasmic side is guarded by juxtaposition of TM4, TM5, TM10, and TM11. This juxtaposition is further stabilized by salt bridges mediated by acidic and basic residues in the conserved A-motif [GX3-(D/E)-(R/K)-X-G-[X]-(R/K)-(R/K); where X is any amino acid] that resides between TM2 and TM3 and/or TM8 and TM9 ^53^. While we see a similar arrangement of the TMs in the MFSD8 cryo-EM structure that is closed to the cytosolic side, we noticed that MFSD8 lacks a canonical A-motif. Other MFS transporters, for example those belonging to the equilibrative nucleotide transporter, proton-dependent oligopeptide transporter, dipeptide uniporter, and vesicular monoamine transporter families, either lack the canonical A-motif entirely or have a modified A-motif ^49,51,52,54–58^. However, these transporters still contain amino acids from TM4, TM5, TM10, and TM11 that come together to close the cytoplasmic gate. For example, the cytoplasmic gate in MFSD1 is formed by amino acids from TM4 (N157), TM5 (F173), TM10 (W373), and TM11 (Y389) ^55^. In VMAT2, a methionine-rich arrangement of amino acids from TM4 (M204), TM5 (R217 and M221), TM10 (M403), and TM11 (Y418 and Y422) keeps the cytosolic gate closed in both luminal-open and luminal-occluded conformations ^49,51^. Because both MFSD1 and VMAT2 are membrane proteins in which the non-cytosolic side faces the acidic lumen, we compared the cytoplasmic face of our cryo-EM structure with luminal-open structures of MFSD1 and VMAT2 to identify amino acids that keep the cytoplasmic gate closed in MFSD8 (**Supplementary Fig. 13e, f**). The cytoplasmic gate residues of MFSD1 match the positions of amino acids R153 (TM4), M169 (TM5), Y438 (TM10), and M454 (TM11) in MFSD8. Comparison with VMAT2 identified the third pair of amino acids in MFSD8 in TM5 (R165) and TM11 (Q450). All three pairs of amino acids identified in MFSD8 not only superposed well with amino acid pairs in the cytoplasmic gates of VMAT2 but also were within spatial distances that could allow cation-π, hydrophobic, and salt-bridge interactions (**Supplementary Fig. 13f**).

Our MD simulation analysis revealed that out of the three pairs of amino acids in MFSD8 that could act as cytosolic gates, the intra-pair distance between R153 and Y438 remained <5 Å throughout the simulations in all three models (**Supplementary Fig. 13g, left**). The mean intra-pair distance of the other two pairs was similar at <5 Å in simulations using MFSD8 with and without G2, with both the mean distance and the spread lower without G2, especially for the M169-M454 pair (**Supplementary Fig. 13g, middle**). However, in the simulations with AF-MFSD8, these pairs showed a mean intra-pair separation of ∼7 Å (**Supplementary Fig. 13g**). Notably, the spread of the minimum intra-pair distance for the M169-M454 and R165-Q450 pairs matched the spread of L9 loop dynamics in the respective simulations, with a greater spread in cases with higher L9 dynamics, suggesting that L9-TM interactions could stabilize the conformation in which the cytoplasmic gate is closed. Because the mean distance between R153 and Y438 remains unchanged across all simulations, we believe they are the primary gate residues that keep the central site closed to the cytosol, with R165, M169, Q450, and M454 stabilizing the closed cytoplasmic gate.

### Potential mechanism of transport in MFSD8

Cl⁻ concentration in the lysosomal lumen is approximately two- to four-times higher than that of the cytosol ^59,60^. This is crucial for maintenance of lysosomal pH, charge balance across the lysosomal membrane, and for the activation of certain lysosomal proteins. To mimic these conditions, we maintained ∼150 mM Cl⁻ in the external solution and ∼20 mM Cl⁻ in the internal solution in our whole-cell automated patch clamp electrophysiology experiments. Our Cl⁻ conductance recordings show that MFSD8 Cl⁻ currents were not influenced by changes in the pH but were sensitive to inhibition by the chloride channel blocker NPPB, suggesting that NPPB binding either restricts the conformational transition of the protein or obstructs the Cl⁻ binding site (**Fig. 1**). Corroborating these observations, our MD simulations map a luminal vestibule that interacts with Cl⁻ and molecular docking experiments predict an overlapping Cl⁻ and NPPB binding site (**Fig. 2a, 2c, and Fig. 3b**). Although we were able to record Cl⁻ currents at pH 7.5, the luminal-open cryo-EM structure of MFSD8 determined under similar conditions does not show a Cl⁻ permeation pathway that extends continuously from luminal face to cytosolic face (**Fig. 1d, 1f, Fig. 3b, and Supplementary Fig. 11**). Similarly, in all our MD simulations of G2-free MFSD8 and MFSD8-G2 complex, Cl⁻ enters the luminal vestibule spontaneously, binds at the central site, and never traverses out to the cytosolic side (**Supplementary Fig. 8**). These observations strongly suggest that there is an additional physiological cue, either in the form of an endogenous substrate, lipid, or a small-molecule, that regulates the opening of MFSD8 to cytosol. In our electrophysiology experiments, we maintained the internal solution at pH 7.2, similar to cytosolic pH, and were able to measure Cl⁻ currents of similar intensity in both pH 5.8 and pH 7.2 extracellular solutions.

Cl⁻-dependent substrate transport has been previously reported in the transporters of the SLC17 subfamily, especially in vesicular glutamate transporters like VGLUT2, which show pH-sensitive Cl⁻ conductance ^29,30,61,62^. It has been suggested that Cl⁻ can bind to VGLUT2 from both the luminal and cytosolic sides; cytosolic binding weakens the salt bridges that stabilize the closed cytoplasmic gate, thereby allowing the central site to access cytosolic glutamate. In the glutamate-bound state, Cl⁻ binding from the luminal side helps to neutralize charge around the glutamate binding site, enabling its dissociation from the protein and activating the transporter for the subsequent cycle of transport ^30,63^. Structures of VGLUT2 also propose a Cl⁻ channel that intersects with glutamate binding and show that the luminal and cytosolic accesses are asymmetric in architecture, charge, and hydropathy. The luminal pathway to the central site in VGLUT2 is predominantly hydrophobic with an entrance composed of negatively charged amino acids and the cytoplasmic pathway to the central site is relatively positively charged and hydrophilic, while the central glutamate site itself is overall positively charged ^63^. In the luminal-open conformation, the VGLUT2 structure also shows a cytosolic constriction formed by hydrogen bonding interactions between histidines in TM5 (H199) and TM10 (H434) with the carbonyl group of N431 ^30^.

However, almost all amino acids identified as critical for Cl⁻ conductance and substrate transport in VGLUT2 are not conserved in MFSD8. Nevertheless, we observe a similar charge and hydropathy asymmetry and cytosolic constriction as in VGLUT2. In MFSD8, the luminal access to the central site is lined with hydrophobic and acidic residues, whereas the central site itself is relatively neutral to positively charged. While we could not identify a *bona fide* cytosolic access to the central site because of R153-Y438 constriction, we notice that the cytosolic face of MFSD8 is positively charged and hydrophilic. VGLUT2, VMAT2, and MFSD1 all adopt a modified alternating-access mechanism of substrate transport, in which protein-specific cytoplasmic gating mechanisms govern additional local conformational changes in the cavity-lining helices during transport. Unlike a rigid two-bundle rocking motion that allows access to the central site from only one side at a time, these modified mechanisms enable states that allow access to the central site from both the lumen and the cytosol ^49,52,55,64,65^. Based on MFSD8’s similarities to VMAT2, MFSD1, and VGLUT2, and our experimental inferences, we surmise that a higher luminal Cl⁻ concentration acts alongside a secondary physiological cue, perhaps the insertion of L9 between the NTD and CTD, to stabilize a substrate-free, luminal-open conformation of MFSD8. However, further investigation is needed to determine not only the nature of the substrate but also whether it binds from the cytosolic or luminal side, and whether substrate transport and Cl⁻ conductance occur through a common site and are mutually exclusive events. If these events are connected, whether Cl⁻ conductance occurs transiently because the central site is accessible to solvent from both the cytosol and the lumen in the occluded conformation, or because MFSD8 transports Cl⁻ down its concentration gradient for secondary active transport, remains to be determined.

## Data availability

The cryo-EM map and the structure coordinates of MFSD8^WT^ have been deposited in the Electron Microscopy Data Bank (EMDB) and the Protein Data Bank (PDB) under the accession codes EMD-76872 and PDB ID 12ZB, respectively.

## Acknowledgements

We thank the staff at the National Center for Advancing Translational Sciences at the National Institutes of Health (NIH), the University of Michigan (U-M) cryo-EM facility, and the UM Center for Chemical Genomics (CCG) for assistance with identification of MFSD8-specific synthetic nanobodies, cryo-EM data collection, and automated patch-clamp electrophysiology experiments, respectively. We also thank all the members of the Mosalaganti lab for helpful discussions on our work. We also thank Anthony Wong, Dr. Qianqian Ma, Dr. Jaimin Rana, and Steve Vander Roest for assistance with molecular cloning, cryo-EM data collection, processing, and electrophysiology.

## Author contributions

V.N. and S.M. conceptualized the study. V.N. established the conditions for expression, purification, nanodisc reconstitution, and cryo-EM sample preparation. B.F., M.G., and A.S. screened synthetic nanobody libraries and shortlisted nanobodies. J.Z. analyzed the binding properties of the selected nanobodies to identify the best candidate for cryo-EM studies. J.Z. and V.N. prepared the cryo-EM sample and collected the data. V.N., A.K., and J.Z. processed the cryo-EM data. V.N. and A.K. built the model and deposited the coordinates. V.N., J.Z., and A.K. analyzed the structure. J.Z. and C.C.H. performed electrophysiology experiments and analyzed the data with V.N. and S.M. V.T. performed M.D. simulations and docking, and analyzed the results with help from J.Z., V.N., and S.M. J.Z., V.N., V.T., C.C.H., and S.M. visualized all the data and wrote the initial draft of the manuscript. All authors contributed to finalizing the manuscript.

## Materials and Methods

### Cloning and site-directed mutagenesis

The gene encoding full-length wild-type human MFSD8 (MFSD8^WT^), synthesized and codon-optimized by GenScript, was cloned into the pEG BacMam expression vector (Addgene plasmid, #160686) between the EcoRI and NotI restriction sites for expression in HEK293S GnTI^-^ cells (ATCC, #CRL-3022), with a C-terminal GFP-Strep-tag-II. The expression constructs with glycine substitution of leucines in the dileucine-based lysosomal targeting motif (MFSD8^LL/GG^) and the single amino acid mutations of MFSD8 (Q87A, Q176A, and R465Q) were made in this MFSD8^WT^ background.

### Cell culture and overexpression of recombinant human MFSD8

For small-scale detergent screening and analysis of protein quality and stability, approximately 1 × 10^6^ adherent HEK293S GnTI^-^ cells were cultured in Dulbecco’s Modified Eagle Medium (DMEM) (Corning) with 10% fetal bovine serum (FBS) at 37°C with 5% CO₂ and were transfected with 1 µg plasmid DNA using TurboFect (Thermo Fisher Scientific) as per the manufacturer’s protocol. 8-12 h after transfection, the culture medium was replaced with fresh warm DMEM containing 10% FBS and 10 mM sodium butyrate, and the cells were cultured at 32°C with 5% CO₂ for an additional 36 h before harvesting.

For large-scale expression and purification of MFSD8^WT^, we used a baculovirus-mediated expression system as described by Goehring et al ^66^. Briefly, the pEG BacMam construct expressing MFSD8^WT^ was transformed into chemically competent DH10Bac cells (Thermo Fisher Scientific), and LacZ^-^ white colonies were selected on LB agar plates supplemented with gentamicin, kanamycin, and tetracycline. 1-2 μg of bacmid DNA purified from transformed DH10Bac cells was transfected into ∼1 × 10^6^ Sf9 cells (ATCC, #CRL-1711) using Cellfectin-II (Gibco). After 96 h at 27°C, the culture supernatant containing recombinant P1 baculovirus was harvested and filtered through a 0.2 μm filter. 200 mL of Sf9 cells at a density of 1 × 10⁶ cells/mL in serum-free Sf-900 III medium were transduced with 200 μL of P1 baculovirus for P2 virus amplification. The transduced Sf9 cells were grown at 27°C for 96 h in a shaking incubator at 120 rpm, then centrifuged at 8000 rpm for 20 min, and the culture supernatant was filtered through a 0.2 μm filter to collect P2 baculovirus. 50 mL of P2 baculovirus was used to transduce 900 mL of HEK293S GnTI⁻ cells at a density of 2.5-3.0 × 10⁶ cells/mL in FreeStyle 293 expression medium supplemented with 2% FBS at 37°C and 5% CO₂ in a shaking incubator at 120 rpm. 8-12 h after transduction, 10 mM sodium butyrate was added, and the cells were cultured at 32°C with 5% CO₂ for an additional 36 h. Cells were harvested by centrifugation at 8,000 × g for 20 min at 4°C, flash-frozen in liquid nitrogen, and stored at -80°C for purification.

For automated patch-clamp recordings, ∼4 × 10^6^ cells were seeded in a 100 mm TC-treated cell culture plate and allowed to attach overnight in DMEM with 10% FBS at 37 °C and 8% CO2. Cells were transfected with 4 μg of MFSD8^WT^ or mutant MFSD8 expression constructs using TurboFect (Thermo Fisher Scientific) per the manufacturer’s instructions. 6 h after transfection, the culture medium was replaced with fresh warm DMEM containing 10 mM sodium butyrate, and the cells were maintained at 37°C with 5% CO₂ for an additional 36 hours until recordings were conducted.

### Automated whole-cell patch-clamp recordings

Automated patch-clamp recordings were performed as previously described ^67,68^. Prior to recording, transfected HEK293S GnTI- cells were harvested, centrifuged at 200 ×g for 5 min, and resuspended in the extracellular solution containing 44 mM NaCl, 100 mM KCl, 2 mM CaCl2, 1 mM MgCl2, 5 mM glucose, and 10 mM HEPES at pH 7.4 (adjusted with NaOH). The cell suspension (∼8 × 10⁵ cells/mL) was held in the instrument cell holder at 10 °C with continuous shaking at 200 rpm until recordings began. Automated patch-clamp recordings were performed at room temperature on the Syncropatch 384PE platform (Nanion Technologies, Munich, Germany), using four-hole 384-well recording chips with a medium resistance of 2-4 MΩ. Whole-cell currents were filtered at 3 kHz, sampled at 10 kHz, and access resistance and apparent membrane capacitance were estimated using the instrument’s built-in protocols. For recordings at pH 5.8, the bath solution contained 145 mM NaCl, 5 mM KCl, 2 mM CaCl2, 1 mM MgCl2, 5 mM glucose, 10 mM HEPES, and 10 mM MES, yielding a final pH of 5.8, while the internal solution contained 110 mM KF, 10 mM KCl, 10 mM NaCl, 10 mM EGTA, and 10 mM HEPES, adjusted to pH 7.2 with KOH. For recordings at pH 7.4, the extracellular solution served as the bath solution. Only recordings with a seal resistance greater than 100 MΩ, series resistance below 10 MΩ, and stable cell capacitance were included in the analysis. Whole-cell currents were recorded at a holding potential of -90 mV, with 200 ms depolarizing steps from -90 to +100 mV in 10 mV increments, followed by a return step to -90 mV to capture tail currents. The current–voltage (I-V) relationships were derived from current amplitudes measured at each potential. The reversal potential (Vrev) was determined from the I-V curve as the voltage at which the net current crossed zero. Current density (pA/pF) was calculated by normalizing the peak current amplitude at 100 mV to the membrane capacitance, thereby accounting for variations in cell size. Tail currents, measured 1 ms after returning to -90 mV, were normalized to their maximum amplitude and plotted against the test potential (-90 to +100 mV).

For Cl⁻ current-blocking experiments, NPPB was added to the recording bath solution at the final concentrations specified in the figure legends. Starting from a holding potential of -90 mV, a depolarization step to +60 mV was applied for 350 ms, and the sequence was repeated every 5 seconds. During each depolarization, the peak outward current amplitude was recorded and normalized to the currents measured before NPPB addition. The concentration-response curve (CRC) for NPPB was generated by testing various final concentrations across a four-hole, 384-well recording chip. Electrophysiological responses were quantified as I/I0, where I was the current measured during compound application, and I0 was the corresponding baseline current without the compound. Pulse generation and data acquisition were performed using the PatchController384 V.1.3.0 and DataController384 V1.2.1 (Nanion Technologies). Data analysis and graphing were performed with DataController 384 V.3.2.0 (Nanion Technologies) and GraphPad Prism V.11.0.2. Concentration-response curves were fitted to a three-parameter sigmoidal model. Activation and deactivation time constants (τ) were calculated by fitting the outward currents elicited at +60 mV and the tail currents recorded after repolarization to -90 mV pulses with a single-exponential function in DataController 384 (Nanion Technologies). The number of cells used for each experimental condition, along with detailed statistical methods, is provided in the figure legends.

### Protein expression and stability analysis

Recombinant protein expression, homogeneity, and stability were analyzed by fluorescence-detected size-exclusion chromatography (FSEC) ^31^. Transfected cells expressing GFP-tagged MFSD8^WT^ or mutant MFSD8 were solubilized at 4°C for 30 min in 1% detergent prepared in 25 mM Tris-HCl, pH 7.5, 200 mM NaCl, 1 mM PMSF, 0.8 μM aprotinin, 2 μg/mL leupeptin, and 2 μM pepstatin A. The solubilized lysate was clarified by ultracentrifugation at 185,000 × g for 1 h at 4°C. The resulting supernatant was passed through a 0.45 μm Spin-X centrifuge filter and the filtrate was analyzed on a Superose 6 Increase 10/300 GL Column (Cytiva Life Sciences) pre-equilibrated with 0.15 mM LMNG, 25 mM Tris-HCl, pH 7.5, and 200 mM NaCl. The eluate was monitored for GFP fluorescence using a fluorometer (Shimadzu Scientific Instruments) with Ex/Em set at 485/510 nm. Thermal stability of the recombinant MFSD8^WT^ was compared in 1% DDM, GDN, LMNG, and digitonin by heating the solubilized and ultracentrifuged lysates at 55 °C for 15 min and analyzing the heat-treated protein by FSEC.

### MFSD8 purification and nanodisc reconstitution

Cell pellets from 1 L HEK293S GnTI- cells expressing MFSD8^WT^ were lysed by sonication in 50 mL of chilled buffer containing 25 mM Tris-HCl, pH 7.5, 200 mM NaCl, 1 mM PMSF, 0.8 μM aprotinin, 2 μg/mL leupeptin, and 2 μM pepstatin A. Cell debris was removed by centrifugation at 4000 × g for 5 min, and the supernatant ultracentrifuged at 185,000 × g for 1 h at 4°C to isolate membranes containing MFSD8^WT^. The membranes were resuspended in 20 mL of cold buffer containing 25 mM Tris-HCl, pH 7.5, 200 mM NaCl, 1 mM PMSF, 0.8 μM aprotinin, 2 μg/mL leupeptin, and 2 μM pepstatin A, and homogenized with a 50 mL glass Dounce homogenizer. The resulting homogenized MFSD8 membrane suspension was either processed immediately for purification or flash-frozen in liquid nitrogen and stored at -80°C until purification. 60 mL of membrane suspension was solubilized at 4°C for 2 h by adding an equal volume of 2% digitonin in 25 mM Tris-HCl, pH 7.5, 200 mM NaCl, 1 mM PMSF, 0.8 μM aprotinin, 2 μg/mL leupeptin, and 2 μM pepstatin A. Insoluble debris was removed by ultracentrifugation at 185,000 × g for 1 h at 4°C, and the clarified supernatant was applied to a column containing 5 mL of Strep-Tactin resin by gravity flow at approximately 0.3 mL/min. Before sample application, the affinity resin was washed with 3 column volumes of 25 mM Tris-HCl, pH 7.5, and 200 mM NaCl, followed by 5 column volumes of 0.5% digitonin, 25 mM Tris-HCl, pH 7.5, and 200 mM NaCl. After sample application, the resin was washed again with 5 column volumes of 0.5% digitonin, 25 mM Tris-HCl, pH 7.5, and 200 mM NaCl to remove nonspecifically bound proteins. MFSD8^WT^ bound to the resin was eluted with 5 mM D-desthiobiotin, 0.5% digitonin, 25 mM Tris-HCl, pH 7.5, and 200 mM NaCl. The size and homogeneity of purified MFSD8 were assessed by FSEC and SDS-PAGE, and protein identity was confirmed by peptide mass fingerprinting. The C-terminal GFP tag was removed by proteolysis with 3C protease at a molar ratio of 1:4 (3C protease: protein) overnight at 4°C.

For nanodisc reconstitution, 1-palmitoyl-2-oleoyl-glycero-3-phosphocholine (POPC) (Avanti Polar Lipids, 850457C) was first solubilized in 2% digitonin, 25 mM Tris-HCl, pH 7.5, and 200 mM NaCl for 30 min at room temperature. Tagless-MFSD8 ^WT^ at 30 μM was mixed with membrane scaffold protein MSP1D1 and POPC at a molar ratio of 1:5:400 and incubated on ice for 1 h. Nanodisc assembly was initiated by gradually removing digitonin using SM Bio-Beads (Bio-Rad) through three sequential incubations of 2 h, 2 h, and overnight on an end-to-end rotator. The reconstitution mixture was then filtered through a 0.45 μm Spin-X centrifuge filter and loaded onto a Superdex 200 Increase 10/300 GL size-exclusion column (Cytiva Life Sciences) pre-equilibrated with 25 mM Tris-HCl, pH 7.5, and 200 mM NaCl. The elution fractions from this step were analyzed by FSEC and SDS-PAGE to separate MFSD8-containing nanodiscs from empty nanodiscs and free MSP1D1. Fractions containing nanodisc-reconstituted MFSD8^ND^ were pooled and concentrated to approximately 2 mg/mL.

### Identification of MFSD8-specific nanobodies and binding validation

MFSD8^ND^ was used as the target for biopanning against a phage-display humanized nanobody library, as previously described ^33^. Four rounds of phage panning were performed to enrich MFSD8-specific binders. To reduce nonspecific enrichment, a negative selection step against empty nanodiscs was introduced after the first round of panning. After the final round, 96 randomly selected clones were sequenced, yielding 13 unique nanobody candidates. To assess the binding properties of these nanobodies, representative clones were analyzed by phage ELISA against MFSD8^ND^ and empty nanodiscs. Absorbance at 450 nm was measured using a PHERAstar FSX plate reader and analyzed in Excel.

To validate complex formation, GFP-tagged MFSD8^ND^ was incubated individually with four of the top nanobodies identified by ELISA (G2, G6, G10, and G12) at an approximate molar ratio of 1:50 on ice for 1 h. After incubation, the samples were passed through a 0.45 μm Spin-X centrifuge filter and analyzed by FSEC to assess shifts in elution volume indicative of complex formation between MFSD8 and the nanobodies.

The biophysical stability of selected nanobodies was further evaluated by nanoDSF and dynamic light scattering (DLS) on a Prometheus Panta instrument (NanoTemper). Each nanobody was analyzed in triplicate at 200 μg/mL using high-sensitivity capillaries (NanoTemper, PR-C006), with 1X PBS included as a control. Fluorescence at 330 and 350 nm was monitored during thermal unfolding, and the first derivative of the 350/330 nm fluorescence ratio was used to determine the inflection temperature of each nanobody. DLS data were acquired in parallel, and the Prometheus Panta software suite was used to estimate particle size as an indicator of temperature-dependent protein aggregation. Because of the relatively robust thermal stability, homogeneity, and high solubility, the nanobody G2 was selected for cryo-EM studies.

### G2 overexpression and purification

The DNA sequence encoding nanobody G2 was cloned into the pComb3XLambda vector and transformed into chemically competent *E. coli* BL21(DE3) cells by heat shock at 42 °C for 45 s and grown on LB agar plates containing ampicillin. Ampicillin-resistant single colonies were used to inoculate 10 mL LB medium supplemented with ampicillin and grown in a shaking incubator overnight at 37 °C. The following day, the culture was expanded into 1 L terrific broth (TB) medium and grown at 37 °C until the OD600 reached 0.7–0.9. G2 expression was then induced with 1 mM IPTG, and the culture was incubated overnight at 30 °C. Cells were harvested by centrifugation at 8,000 rpm for 20 min at 4 °C, and the cell pellets were stored at -80 °C until purification.

For purification, the pellet was resuspended in 50 mL of cold PBS supplemented with 500 mM NaCl, 10 mM imidazole, 1 tablet of EDTA-free protease inhibitor cocktail (Sigma), and 500,000 units of polymyxin B (Sigma), then incubated at 37 °C with shaking for 1h. The lysate was clarified by centrifugation at 12,000 rpm for 25 min at 4 °C, and the supernatant was filtered through a 0.45 μm filter before incubation with Ni-NTA resin. The filtered lysate was mixed with 1.5 mL of pre-equilibrated Ni-NTA resin and incubated for 1 h at 4 °C with gentle stirring using a magnetic stir bar. The resin was washed twice with PBS containing 300 mM NaCl and 20 mM imidazole, and bound G2 was eluted in 1 mL fractions using an imidazole gradient of 50-200 mM in PBS containing 250 mM NaCl. Elution fractions were analyzed by absorbance at 280 nm and SDS-PAGE. Fractions containing G2 were pooled, concentrated using a 10 kDa molecular weight cutoff centrifugal concentrator, and further purified by size-exclusion chromatography on a Superdex 200 Increase column (Cytiva Life Sciences) equilibrated in PBS. Elution fractions corresponding to G2 were pooled, concentrated to >5 mg/mL, aliquoted, flash-frozen in liquid nitrogen, and stored at -80°C until use.

### Bio-Layer Interferometry (BLI)

Nanobody binding kinetics were measured on the OctetRED96 instrument (Sartorius) using black 96-well plates at 25 °C with orbital shaking at 1000 rpm. Anti-Penta-His (HIS1K) biosensors were pre-hydrated in 25 mM Tris, pH 7.5, and 200 mM NaCl for 15 min prior to use. 5 μM His-tagged G2 was diluted in 25 mM Tris, pH 7.5, and 200 mM NaCl and immobilized onto HIS1K biosensors for 2,700 s to a loading response of approximately 1.5 nm. Following loading, sensors were equilibrated in 25 mM Tris, pH 7.5, and 200 mM NaCl for 300 s to wash away unbound protein and establish a stable baseline response. For kinetic analysis, G2-loaded biosensors were transferred into wells containing 50-1,000 nM MFSD8^ND^ for 300 s followed by incubation in 25 mM Tris, pH 7.5, and 200 mM NaCl for 600 s to monitor association and dissociation respectively. To control for nonspecific binding and bulk signal contributions, reference measurements were performed using 50 nM empty nanodiscs, and the resulting signals were subtracted from the binding responses observed with MFSD8^ND^. Sensorgrams were processed and analyzed using ForteBio Octet Data Analysis v 7.1. Binding curves were globally fit using a 1:1 Langmuir binding model to determine the association rate constant (k_on_), dissociation rate constant (k_off_), and equilibrium dissociation constant (K_D_). Only fits with R² ≥ [0.95] were included in the final analysis.

### Cryo-EM sample preparation and data collection

MFSD8^ND^ was incubated with G2 at a 1:2 molar ratio on ice for 1 hour to allow complex formation, followed by filtration through a 0.22 μm filter and size-exclusion chromatography on a Superdex 200 Increase 10/300 GL column pre-equilibrated in 25 mM Tris-HCl, pH 7.5, and 200 mM NaCl. Fractions from the size-exclusion column were analyzed by FSEC and SDS-PAGE, and homogenous and pure fractions containing the MFSD8^ND^-G2 complex were pooled and concentrated to 3 mg/mL for cryo-EM sample preparation. 3 μL of MFSD8^ND^-G2 complex was applied to UltrAuFoil R1.2/1.3 300 mesh holey-gold grids (Quantifoil GmbH), glow discharged (PELCO) for 60 s at 15 mA under 0.25 mbar air pressure. Grids were then blotted for 2.5 s at 18°C and 100% humidity and plunge-frozen in liquid ethane using a FEI Vitrobot IV (Thermo Fisher Scientific). Single-particle cryo-EM data were collected on a Titan Krios G4i transmission electron microscope (Thermo Fisher Scientific) equipped with a 300 kV K3 direct electron detector (Gatan Inc.) and BioQuantum GIF energy filter (Gatan Inc.). Movies were recorded at a calibrated pixel size of 0.83 Å. During data acquisition, the energy filter slit width was set to 20 eV and automatically aligned every hour using SerialEM ^69^. A total of 46,104 movies were collected over a nominal defocus range of -0.8 to -2.2 μm, with a cumulative electron exposure of ∼50 e^-^ Å^-2^ per movie that was fractionated over 50 frames at a dose rate of ∼17 e^-^ per pixel per second.

#### Cryo-EM data processing

Data processing was performed entirely using CryoSPARC (v 4.4.1) ^70^. A total of 46,104 movie stacks were subjected to patch-based motion correction and contrast transfer function (CTF) estimation, followed by manual curation of the resulting micrographs based on ice thickness and CTF-fit resolution, yielding 40,135 micrographs for particle picking. Particles were picked using the elliptical Gaussian blob picker with a particle diameter range of 80-120 Å. In total, 23,672,710 particles were extracted with a box size of 256 pixels using 4x binning and subjected to iterative 2D classification, yielding 3,320,592 particles with clear particle features. To generate initial 3D references, a subset of 655,159 particles was used for multi-class *ab initio* reconstruction. 3D class average showing a conspicuous transmembrane region with G2 density was selected as the “good” reference, whereas classes lacking these features were used as decoy volumes for subsequent heterogeneous refinement. The resulting 464,777 cleaned particles were then further sorted by four parallel rounds of focused 3D classification using a mask encompassing the MFSD8 transmembrane domain. The mask was generated in Chimera by manually removing MSP1D1 nanodisc density from the best *ab initio* class and was imported into CryoSPARC with a threshold of 0.076 and a dilation radius of 1 pixel. Particles assigned to the best classes from each of the four focused 3D classifications were pooled, and duplicate particles were removed, yielding a final dataset of 200,499 particles. This final particle stack was first subjected to homogeneous refinement, resulting in a reconstruction at 3.45 Å resolution. Per-particle and per-exposure defocus values were subsequently refined by local CTF refinement and global CTF refinement, respectively. Finally, local refinement was performed using the same focused mask to improve map quality, yielding a final reconstruction at 3.3 Å resolution according to the FSC_0.143_ criterion.

#### Model building, refinement, and structure analysis

The 3.3 Å sharpened map was used to build a preliminary model using ModelAngelo ^71^. The model was then manually edited and inspected in Coot to improve model-to-map agreement, amino acid orientation assignments, and fit of the model in poorly resolved regions of the map coot ^72^. The final model was refined against the cryo-EM density map using real-space refinement in Phenix ^73^. Putative ion permeation pathways in the cryo-EM structure of MFSD8 were analyzed using CAVER 3.0.3 ^34^. Tunnel calculations were performed with a probe radius of 0.9 Å, and tunnel-lining residues were defined using a 3.0 Å contact cutoff and visualized in ChimeraX for analysis. The experimentally determined cryo-EM structure of MFSD8 was used to model disease-associated missense mutations of MFSD8 using the FoldX web server (https://foldxsuite.crg.eu/) ^45^. Structure-based sequence conservation and structure homology analyses were performed using the ConSurf server (https://consurf.tau.ac.il/) ^44^ and DALI server (http://ekhidna2.biocenter.helsinki.fi/dali/) ^74^.

#### Molecular dynamics simulation

All simulations were performed using GROMACS 2025.4 and CHARMM36m force field ^75–77^. The LINCS algorithm was used to constrain all bonds involving hydrogen atoms ^78^. The temperature was maintained at 310 K using a velocity rescaling (v-rescale) thermostat with a time constant of 1 ps, and the pressure was maintained at 1 bar using a stochastic cell rescaling (C-rescale) barostat with semi-isotropic coupling and a time constant of 5 ps ^79,80^. Non-bonded interactions were treated using the Verlet cutoff scheme and the Particle Mesh Ewald method with a 1.2 nm cutoff ^81–83^. The WYF parameters for cation-pi interactions were considered along with hydrogen mass repartitioning (HMR) ^84,85^. The active HMR allows longer timesteps and therefore the integration timestep for the production simulation was kept 4 fs.

For system preparation, the AlphaFold structure of MFSD8 was used as a template to model missing residues in the cryo-EM MFSD8 structure using MODELLER ^86,87^. The best model based on the DOPE score was selected for the simulation study ^88^. Three systems were considered for the simulation study, including (i) experimental MFSD8 without nanobody G2 (G2-free MFSD8), (ii) experimental MFSD8 with nanobody G2 (MFSD8-G2 complex), and (iii) AF3 model of MFSD8 (AF-MFSD8). The AF3 model was included to assess the movement of L9, which has an open L9 conformation compared to the closed L9 of the experimental MFSD8 models. The minimized apo structure was inserted into the membrane using CHARMM-GUI ^89–91^. The membrane lipids were selected to mimic the lysosomal membrane composition ^92^. The orientation of protein in the bilayer was determined using PPM ^93^. The system was solvated with the TIP3P water model in a rectangular water box ^94^. The ionic concentration was set to 150 mM using K^+^ and Cl⁻ ions. Input files for energy minimization, equilibration in the NVT and NPT ensembles, and production simulation in the NPT ensemble at 310 K were generated.

Energy minimization was performed until the maximum force on any atom was below 1000 kJ/mol/nm. The standard multi step equilibration protocol was followed which included gradual release of restraints on heavy atoms and equilibration in the NVT and NPT ensembles. The equilibration mdp files were updated to increase the equilibration time for each step, and the total equilibration time was 37 ns. The equilibration was assessed for thermal stability, protein backbone stability, and area per lipid stability before proceeding to the production simulation in the NPT ensemble. Three independent simulations of one microsecond each were performed with different randomized initial velocities.

#### Analysis post molecular dynamics simulation

The trajectory was processed to correct for the periodicity and visualized in VMD ^95^. The GROMACS functionality was used to calculate the RMSD of the protein backbone, RMSF, and mass density profiles. The area per lipid was estimated using FATSLiM ^96^.

##### a. Trajectory clustering

Trajectory clustering was performed to obtain the centroid models. All three replicates were concatenated after excluding the initial 100 ns of each replicate. The concatenated trajectory of the “G2-free MFSD8” system was used to scan and determine the RMSD cutoff based on the number of clusters and their proportions. The other two systems were clustered using the same cutoff to generate the centroid models.

##### b. Pore analysis

The possible pore radius across the simulation time at each depth along the membrane normal was assessed using the CHAP tool ^97^. The intraprotein contacts were calculated using GetContacts, excluding the initial 100 ns ^98^.

##### c. Chloride interaction analysis

Custom python scripts using MDAnalysis and ProLIF were used to calculate the chloride entry time and chloride interacting residues along with the type (cationic or Van Der Waals) and persistence of interaction ^99,100^. The chloride binding residues were defined based on consensus interacting residues across replicates and across systems. The initial 100 ns were not considered for evaluating the consensus chloride-interacting residues.

##### d. Chloride entry and occupancy analysis

All the simulation trajectories, except one (from the AF-MFSD8 system), show unbiased chloride entry into the MFSD8. The profile for each chloride entry event was analyzed as follows: A per-frame protein envelope was used to define the boundaries along three dimensions. The protein was divided into 1 Å slabs along the membrane normal, and the protein atoms defined the x, y extent within each slab. The entry window was defined as the chloride ion entry within the protein envelope until it reached the binding pocket residues and remained there for 5 ns. The interaction distance cutoff is 4.5 Å for cationic residues and 4 Å for other residues. The possible gating residues for each entry event were defined as a pair of residues that interact with each other, with chloride between their tip atoms, and the two residues should belong to different TMHs. Occupancy was defined as the number of chloride ions within the binding pocket per frame. The availability of chloride was also evaluated as the number of chloride ions that were not occupying the pocket in that frame but were within 1 nm of any atom of a binding pocket residue and on the luminal side of the pocket centre, the pocket centre being taken as the median position of the binding pocket atoms along the membrane normal.

#### In silico docking of NPPB

The loop-filled model of MFSD8 without nanobody was prepared using the protein preparation module in Schrödinger software platform ^101^. It included adding a capping residue at the N-terminus, protonation at acidic pH (4.5), hydrogen-bond optimization, and restrained minimization. The MFSD8 structure was used to identify potential ligand-binding sites using Schrödinger’s SiteMap tool ^102^. The top predicted site with a favorable score was selected to generate the receptor grid for ligand docking. The structure of the chloride channel blocker, 5-Nitro-2-(3-phenylpropylamino) benzoic acid (NPPB), was retrieved from PubChem and processed using Schrödinger’s “LigPrep” module for protonation at pH 4.5 and stereochemistry ^103^. NPPB was docked using the Glide XP protocol ^104^. The binding energy of NPPB was predicted using MMGBSA. Protein residues within 5 Å of NPPB were allowed constrained flexibility for MMGBSA calculation.

## References

1. Fowler, S. & De Duve, C. Digestive Activity of Lysosomes. J. Biol. Chem. 244, 471–481 (1969).

2. Lawrence, R. E. & Zoncu, R. The lysosome as a cellular centre for signalling, metabolism and quality control. Nat. Cell Biol. 21, 133–142 (2019).

3. Yoshimori, T., Yamamoto, A., Moriyama, Y., Futai, M. & Tashiro, Y. Bafilomycin A1, a specific inhibitor of vacuolar-type H(+)-ATPase, inhibits acidification and protein degradation in lysosomes of cultured cells. J. Biol. Chem. 266, 17707–17712 (1991).

4. Xu, H. & Ren, D. Lysosomal Physiology. Annu. Rev. Physiol. 77, 57–80 (2015).

5. Leung, K., Chakraborty, K., Saminathan, A. & Krishnan, Y. A DNA nanomachine chemically resolves lysosomes in live cells. Nat. Nanotechnol. 14, 176–183 (2019).

6. Wang, W. et al. A voltage-dependent K+ channel in the lysosome is required for refilling lysosomal Ca2+ stores. J. Cell Biol. 216, 1715–1730 (2017).

7. Mole, S. E. & Cotman, S. L. Genetics of the neuronal ceroid lipofuscinoses (Batten disease). Biochim. Biophys. Acta BBA - Mol. Basis Dis. 1852, 2237–2241 (2015).

8. Zhang, Y., Du, B., Zou, M., Peng, B. & Rao, Y. Neuronal Ceroid Lipofuscinosis—Concepts, Classification, and Avenues for Therapy. CNS Neurosci. Ther. 31, e70261 (2025).

9. Tohma, H., Hepworth, A. R., Shavlakadze, T., Grounds, M. D. & Arthur, P. G. Quantification of Ceroid and Lipofuscin in Skeletal Muscle. J. Histochem. Cytochem. 59, 769–779 (2011).

10. Radke, J., Stenzel, W. & Goebel, H. H. Human NCL Neuropathology. Biochim. Biophys. Acta BBA - Mol. Basis Dis. 1852, 2262–2266 (2015).

11. Bozorg, S., Ramirez-Montealegre, D., Chung, M. & Pearce, D. A. Juvenile Neuronal Ceroid Lipofuscinosis (JNCL) and the Eye. Surv. Ophthalmol. 54, 463–471 (2009).

12. Jankowiak, W. et al. Retinal Degeneration in Mice Deficient in the Lysosomal Membrane Protein CLN7. Investig. Opthalmology Vis. Sci. 57, 4989 (2016).

13. Damme, M. et al. Gene disruption of Mfsd8 in mice provides the first animal model for CLN7 disease. Neurobiol. Dis. 65, 12–24 (2014).

14. Brandenstein, L., Schweizer, M., Sedlacik, J., Fiehler, J. & Storch, S. Lysosomal dysfunction and impaired autophagy in a novel mouse model deficient for the lysosomal membrane protein Cln7. Hum. Mol. Genet. 25, 777–791 (2016).

15. Kohlschütter, A., Schulz, A., Bartsch, U. & Storch, S. Current and Emerging Treatment Strategies for Neuronal Ceroid Lipofuscinoses. CNS Drugs 33, 315–325 (2019).

16. Ziółkowska, E. A. et al. Neuronal ceroid lipofuscinosis: underlying mechanisms and emerging therapeutic targets. Nat. Rev. Neurol. 21, 606–622 (2025).

17. Perland, E., Bagchi, S., Klaesson, A. & Fredriksson, R. Characteristics of 29 novel atypical solute carriers of major facilitator superfamily type: evolutionary conservation, predicted structure and neuronal co-expression. Open Biol. 7, 170142 (2017).

18. Yan, N. Structural Biology of the Major Facilitator Superfamily Transporters. Annu. Rev. Biophys. 44, 257–283 (2015).

19. Drew, D., North, R. A., Nagarathinam, K. & Tanabe, M. Structures and General Transport Mechanisms by the Major Facilitator Superfamily (MFS). Chem. Rev. 121, 5289–5335 (2021).

20. Siintola, E. et al. The Novel Neuronal Ceroid Lipofuscinosis Gene MFSD8 Encodes a Putative Lysosomal Transporter. Am. J. Hum. Genet. 81, 136–146 (2007).

21. Sharifi, A. et al. Expression and lysosomal targeting of CLN7, a major facilitator superfamily transporter associated with variant late-infantile neuronal ceroid lipofuscinosis. Hum. Mol. Genet. 19, 4497–4514 (2010).

22. Steenhuis, P., Herder, S., Gelis, S., Braulke, T. & Storch, S. Lysosomal Targeting of the CLN7 Membrane Glycoprotein and Transport Via the Plasma Membrane Require a Dileucine Motif. Traffic 11, 987–1000 (2010).

23. Danyukova, T. et al. Loss of CLN7 results in depletion of soluble lysosomal proteins and impaired mTOR reactivation. Hum. Mol. Genet. 27, 1711–1722 (2018).

24. Huber, R. J., Gray, J. & Kim, W. D. Loss of mfsd8 alters the secretome during Dictyostelium aggregation. Eur. J. Cell Biol. 102, 151361 (2023).

25. Xiang, Q. et al. Non-targeted Metabolomics Reveals the Potential Role of MFSD8 in Metabolism in Human Endothelial Cells. Mol. Biotechnol. 68, 631–643 (2026).

26. Wang, Y. et al. CLN7 is an organellar chloride channel regulating lysosomal function. Sci. Adv. 7, eabj9608 (2021).

27. Zhang, X. C., Zhao, Y., Heng, J. & Jiang, D. Energy coupling mechanisms of MFS transporters. Protein Sci. 24, 1560–1579 (2015).

28. Henderson, R. K., Fendler, K. & Poolman, B. Coupling efficiency of secondary active transporters. Curr. Opin. Biotechnol. 58, 62–71 (2019).

29. Schenck, S., Wojcik, S. M., Brose, N. & Takamori, S. A chloride conductance in VGLUT1 underlies maximal glutamate loading into synaptic vesicles. Nat. Neurosci. 12, 156–162 (2009).

30. Li, F. et al. Ion transport and regulation in a synaptic vesicle glutamate transporter. Science 368, 893–897 (2020).

31. Hattori, M., Hibbs, R. E. & Gouaux, E. A Fluorescence-Detection Size-Exclusion Chromatography-Based Thermostability Assay for Membrane Protein Precrystallization Screening. Structure 20, 1293–1299 (2012).

32. Efremov, R. G., Gatsogiannis, C. & Raunser, S. Lipid Nanodiscs as a Tool for High-Resolution Structure Determination of Membrane Proteins by Single-Particle Cryo-EM. in Methods in Enzymology vol. 594 1–30 (Elsevier, 2017).

33. Fu, Y. et al. A humanized nanobody phage display library yields potent binders of SARS CoV-2 spike. PLOS ONE 17, e0272364 (2022).

34. Chovancova, E. et al. CAVER 3.0: A Tool for the Analysis of Transport Pathways in Dynamic Protein Structures. PLoS Comput. Biol. 8, e1002708 (2012).

35. Dutzler, R., Campbell, E. B., Cadene, M., Chait, B. T. & MacKinnon, R. X-ray structure of a ClC chloride channel at 3.0 Å reveals the molecular basis of anion selectivity. Nature 415, 287–294 (2002).

36. Zeng, Z. W., Linsdell, P. & Pomès, R. Molecular dynamics study of Cl− permeation through cystic fibrosis transmembrane conductance regulator (CFTR). Cell. Mol. Life Sci. 80, 51 (2023).

37. Kousi, M., Lehesjoki, A.-E. & Mole, S. E. Update of the mutation spectrum and clinical correlations of over 360 mutations in eight genes that underlie the neuronal ceroid lipofuscinoses. Hum. Mutat. 33, 42–63 (2012).

38. Khan, K. N. et al. Specific Alleles of *CLN7* / *MFSD8*, a Protein That Localizes to Photoreceptor Synaptic Terminals, Cause a Spectrum of Nonsyndromic Retinal Dystrophy. Investig. Opthalmology Vis. Sci. 58, 2906 (2017).

39. Jilani, A. et al. High diagnostic yield of direct Sanger sequencing in the diagnosis of neuronal ceroid lipofuscinoses. JIMD Rep. 50, 20–30 (2019).

40. Aiello, C. et al. Mutations in MFSD8/CLN7 are a frequent cause of variant-late infantile neuronal ceroid lipofuscinosis. Hum. Mutat. 30, E530–E540 (2009).

41. Aldahmesh, M. A., Al-Hassnan, Z. N., Aldosari, M. & Alkuraya, F. S. Neuronal ceroid lipofuscinosis caused by MFSD8 mutations: a common theme emerging. neurogenetics 10, 307–311 (2009).

42. Kousi, M. et al. Mutations in CLN7/MFSD8 are a common cause of variant late-infantile neuronal ceroid lipofuscinosis. Brain 132, 810–819 (2009).

43. Patiño, L. C. et al. Exome Sequencing Is an Efficient Tool for Variant Late-Infantile Neuronal Ceroid Lipofuscinosis Molecular Diagnosis. PLoS ONE 9, e109576 (2014).

44. Ashkenazy, H. et al. ConSurf 2016: an improved methodology to estimate and visualize evolutionary conservation in macromolecules. Nucleic Acids Res. 44, W344–W350 (2016).

45. Schymkowitz, J. et al. The FoldX web server: an online force field. Nucleic Acids Res. 33, W382–W388 (2005).

46. Huang, J. et al. TTYH3 regulates a lysosomal chloride conductance and controls lysosomal fusion, autophagy and senescence. Cell Rep. 45, 117703 (2026).

47. Radestock, S. & Forrest, L. R. The Alternating-Access Mechanism of MFS Transporters Arises from Inverted-Topology Repeats. J. Mol. Biol. 407, 698–715 (2011).

48. Van Kempen, M. et al. Fast and accurate protein structure search with Foldseek. Nat. Biotechnol. 42, 243–246 (2024).

49. Wang, Y. et al. Transport and inhibition mechanism for VMAT2-mediated synaptic vesicle loading of monoamines. Cell Res. 34, 47–57 (2024).

50. Pascoa, T. C. et al. Crystal structure of the human organic anion transporter MFSD10 (TETRAN). Worldwide Protein Data Bank 10.2210/PDB6S4M/PDB (2024).

51. Structural mechanisms for VMAT2 inhibition by tetrabenazine. eLife 12, RP91973 (2024).

52. Pidathala, S. et al. Mechanisms of neurotransmitter transport and drug inhibition in human VMAT2. Nature 623, 1086–1092 (2023).

53. Quistgaard, E. M., Löw, C., Guettou, F. & Nordlund, P. Understanding transport by the major facilitator superfamily (MFS): structures pave the way. Nat. Rev. Mol. Cell Biol. 17, 123–132 (2016).

54. Wright, N. J. & Lee, S.-Y. Structures of human ENT1 in complex with adenosine reuptake inhibitors. Nat. Struct. Mol. Biol. 26, 599–606 (2019).

55. Jungnickel, K. E. J. et al. MFSD1 with its accessory subunit GLMP functions as a general dipeptide uniporter in lysosomes. Nat. Cell Biol. 26, 1047–1061 (2024).

56. Fowler, P. W. et al. Gating Topology of the Proton-Coupled Oligopeptide Symporters. Structure 23, 290–301 (2015).

57. Parker, J. L. et al. Cryo-EM structure of PepT2 reveals structural basis for proton-coupled peptide and prodrug transport in mammals. Sci. Adv. (2021).

58. The mechanism of mammalian proton-coupled peptide transporters. eLife 13, RP96507 (2024).

59. Li, P., Gu, M. & Xu, H. Lysosomal Ion Channels as Decoders of Cellular Signals. Trends Biochem. Sci. 44, 110–124 (2019).

60. Hu, M. et al. The ion channels of endomembranes. Physiol. Rev. 104, 1335–1385 (2024).

61. Busch, A. E. et al. Expression of a renal type I sodium/phosphate transporter (NaPi-1) induces a conductance in Xenopus oocytes permeable for organic and inorganic anions. Proc. Natl. Acad. Sci. 93, 5347–5351 (1996).

62. Bröer, S. et al. Chloride Conductance and P i Transport are Separate Functions Induced by the Expression of NaPi-1 in Xenopus Oocytes. J. Membr. Biol. 164, 71–77 (1998).

63. Li, F. et al. Substrate recognition and allosteric regulation of synaptic vesicle glutamate transporter VGLUT2. Nat. Struct. Mol. Biol. 32, 1479–1487 (2025).

64. Wei, F., Liu, H., Zhang, W., Wang, J. & Zhang, Y. Drug inhibition and substrate transport mechanisms of human VMAT2. Nat. Commun. 16, 323 (2025).

65. Im, D. et al. Neurotransmitter recognition by human vesicular monoamine transporter 2. Nat. Commun. 15, 7661 (2024).

66. Goehring, A. et al. Screening and large-scale expression of membrane proteins in mammalian cells for structural studies. Nat. Protoc. 9, 2574–2585 (2014).

67. Ma, Q. et al. Insights into the structure and modulation of human TWIK-2. Nat. Commun. 17, 2201 (2026).

68. Obergrussberger, A. et al. Automated Patch Clamp Meets High-Throughput Screening: 384 Cells Recorded in Parallel on a Planar Patch Clamp Module. SLAS Technol. 21, 779–793 (2016).

69. Mastronarde, D. N. Automated electron microscope tomography using robust prediction of specimen movements. J. Struct. Biol. 152, 36–51 (2005).

70. Punjani, A., Rubinstein, J. L., Fleet, D. J. & Brubaker, M. A. cryoSPARC: algorithms for rapid unsupervised cryo-EM structure determination. Nat. Methods 14, 290–296 (2017).

71. Jamali, K. et al. Automated model building and protein identification in cryo-EM maps. Nature 628, 450–457 (2024).

72. Emsley, P., Lohkamp, B., Scott, W. G. & Cowtan, K. Features and development of *Coot*. Acta Crystallogr. D Biol. Crystallogr. 66, 486–501 (2010).

73. Adams, P. D., et al. *PHENIX* : a comprehensive Python-based system for macromolecular structure solution. Acta Crystallogr. D Biol. Crystallogr. 66, 213–221 (2010).

74. Holm, L., Laiho, A., Törönen, P. & Salgado, M. DALI shines a light on remote homologs: One hundred discoveries. Protein Sci. 32, e4519 (2023).

75. Abraham, M. J. et al. GROMACS: High performance molecular simulations through multi-level parallelism from laptops to supercomputers. SoftwareX 1–2, 19–25 (2015).

76. Huang, J. et al. CHARMM36m: an improved force field for folded and intrinsically disordered proteins. Nat. Methods 14, 71–73 (2017).

77. Klauda, J. B. et al. Update of the CHARMM All-Atom Additive Force Field for Lipids: Validation on Six Lipid Types. J. Phys. Chem. B 114, 7830–7843 (2010).

78. Hess, B., Bekker, H., Berendsen, H. J. C. & Fraaije, J. G. E. M. LINCS: A linear constraint solver for molecular simulations. J. Comput. Chem. 18, 1463–1472 (1997).

79. Bussi, G., Donadio, D. & Parrinello, M. Canonical sampling through velocity rescaling. J. Chem. Phys. 126, 014101 (2007).

80. Bernetti, M. & Bussi, G. Pressure control using stochastic cell rescaling. J. Chem. Phys. 153, 114107 (2020).

81. Páll, S. & Hess, B. A flexible algorithm for calculating pair interactions on SIMD architectures. Comput. Phys. Commun. 184, 2641–2650 (2013).

82. Darden, T., York, D. & Pedersen, L. Particle mesh Ewald: An *N* ⋅log(*N*) method for Ewald sums in large systems. J. Chem. Phys. 98, 10089–10092 (1993).

83. Essmann, U. et al. A smooth particle mesh Ewald method. J. Chem. Phys. 103, 8577–8593 (1995).

84. Hopkins, C. W., Le Grand, S., Walker, R. C. & Roitberg, A. E. Long-Time-Step Molecular Dynamics through Hydrogen Mass Repartitioning. J. Chem. Theory Comput. 11, 1864– 1874 (2015).

85. Gao, Y. et al. CHARMM-GUI Supports Hydrogen Mass Repartitioning and Different Protonation States of Phosphates in Lipopolysaccharides. J. Chem. Inf. Model. 61, 831– 839 (2021).

86. Abramson, J. et al. Accurate structure prediction of biomolecular interactions with AlphaFold 3. Nature 630, 493–500 (2024).

87. Šali, A. & Blundell, T. L. Comparative Protein Modelling by Satisfaction of Spatial Restraints. J. Mol. Biol. 234, 779–815 (1993).

88. Shen, M. & Sali, A. Statistical potential for assessment and prediction of protein structures. Protein Sci. 15, 2507–2524 (2006).

89. Jo, S., Kim, T., Iyer, V. G. & Im, W. CHARMM-GUI: A web-based graphical user interface for CHARMM. J. Comput. Chem. 29, 1859–1865 (2008).

90. Wu, E. L. et al. CHARMM-GUI *Membrane Builder* toward realistic biological membrane simulations. J. Comput. Chem. 35, 1997–2004 (2014).

91. Lee, J. et al. CHARMM-GUI Input Generator for NAMD, GROMACS, AMBER,OpenMM, and CHARMM/OpenMM Simulations Using the CHARMM36 AdditiveForce Field. J. Chem. Theory Comput. 12, 405–413 (2016).

92. Patel, I. & Malhotra, N. Mechanistic Insightsinto How Juxtamembrane ResidueModulation Leads To LAMP2A Inactivation in Chaperone-Mediated Autophagy. J. Phys. Chem. B 129, 12186–12199 (2025).

93. Lomize, M. A., Pogozheva, I. D., Joo, H., Mosberg, H. I. & Lomize, A. L. OPM database and PPM web server: resources for positioning of proteins in membranes. Nucleic Acids Res. 40, D370–D376 (2012).

94. Jorgensen, W. L., Chandrasekhar, J., Madura, J. D., Impey, R. W. & Klein, M. L. Comparison of simple potential functions for simulating liquid water. J. Chem. Phys. 79, 926–935 (1983).

95. Humphrey, W., Dalke, A. & Schulten, K. VMD: Visual molecular dynamics. J. Mol. Graph. 14, 33–38 (1996).

96. Buchoux, S. FATSLiM: a fast and robust software to analyze MD simulations of membranes. Bioinformatics 33, 133–134 (2017).

97. Klesse, G., Rao, S., Sansom, M. S. P. & Tucker, S. J. CHAP: A Versatile Tool for the Structural and Functional Annotation of Ion Channel Pores. J. Mol. Biol. 431, 3353–3365 (2019).

98. Venkatakrishnan, A. J. et al. Uncovering patterns of atomic interactions in static and dynamic structures of proteins. Preprint at 10.1101/840694 (2019).

99. Michaud-Agrawal, N., Denning, E. J., Woolf, T. B. & Beckstein, O. MDAnalysis: A toolkit for the analysis of molecular dynamics simulations. J. Comput. Chem. 32, 2319–2327 (2011).

100. Bouysset, C. & Fiorucci, S. ProLIF: a library to encode molecular interactions as fingerprints. J. Cheminformatics 13, 72 (2021).

101. Madhavi Sastry, G., Adzhigirey, M., Day, T., Annabhimoju, R. & Sherman, W. Protein and ligand preparation: parameters, protocols, and influence on virtual screening enrichments. J. Comput. Aided Mol. Des. 27, 221–234 (2013).

102. Halgren, T. A. Identifying and Characterizing Binding Sites and Assessing Druggability. J. Chem. Inf. Model. 49, 377–389 (2009).

103. Kim, S. et al. PubChem 2023 update. Nucleic Acids Res. 51, D1373–D1380 (2023).

104. Friesner, R. A. et al. Extra Precision Glide: Docking and Scoring Incorporating a Model of Hydrophobic Enclosure for Protein−Ligand Complexes. J. Med. Chem. 49, 6177–6196 (2006).

