## Supplementary Material for "Molecular basis of chloride recognition in human lysosomal MFSD8/CLN7"

*Correspondence: navratna@umich.edu (V.N.) or mosalaga@umich.edu (S.M.)


**This file includes:**

Supplementary Figures 1-13

Supplementary Tables 1-2

Supplementary References 1-37

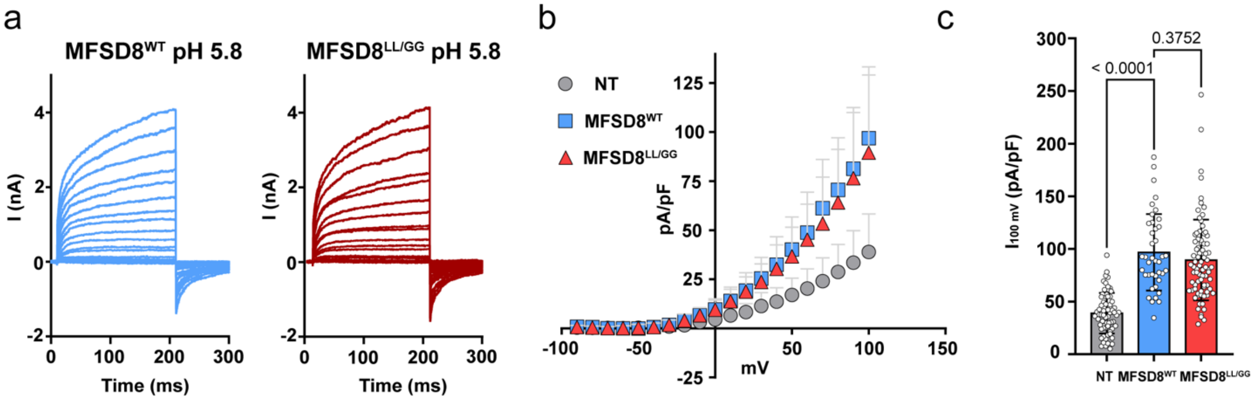



**Supplementary Fig. 1: Comparison of $Cl^-$ conductance of $MFSD8^{WT}$ and $MFSD8^{LL/GG}$ at pH 5.5.** **a.** A comparison of representative whole-cell currents recorded at pH 5.8 from cells expressing $MFSD8^{WT}$ or the MFSD8 dileucine mutant L13G/L14G ($MFSD8^{LL/GG}$) suggests that this mutation, which improves plasma membrane targeting, does not affect the $Cl^-$ conductance. Currents were elicited by 200 ms voltage-clamp steps from -90 to +100 mV in 10 mV increments. **b.** The current-voltage (I-V) relationships at pH 5.8 for cells expressing $MFSD8^{WT}$ and $MFSD8^{LL/GG}$ [NT (grey), n = 66; $MFSD8^{WT}$ (blue), n = 40; $MFSD8^{LL/GG}$ (red), n = 79]. Current amplitudes, normalized to membrane capacitance, are presented as current density (pA/pF) and shown as mean ± SD. **c.** Maximal current densities (pA/pF) at 100 mV in NT, $MFSD8^{WT}$, and $MFSD8^{LL/GG}$ cells at pH 5.8 [NT (grey), n = 66; $MFSD8^{WT}$ (blue), n = 40; $MFSD8^{LL/GG}$ (red), n = 79]. Bars represent the mean ± SD, and circles indicate individual-cell recordings. Statistical significance was assessed using an unpaired t-test with Welch’s correction. *P* values are indicated above each comparison.

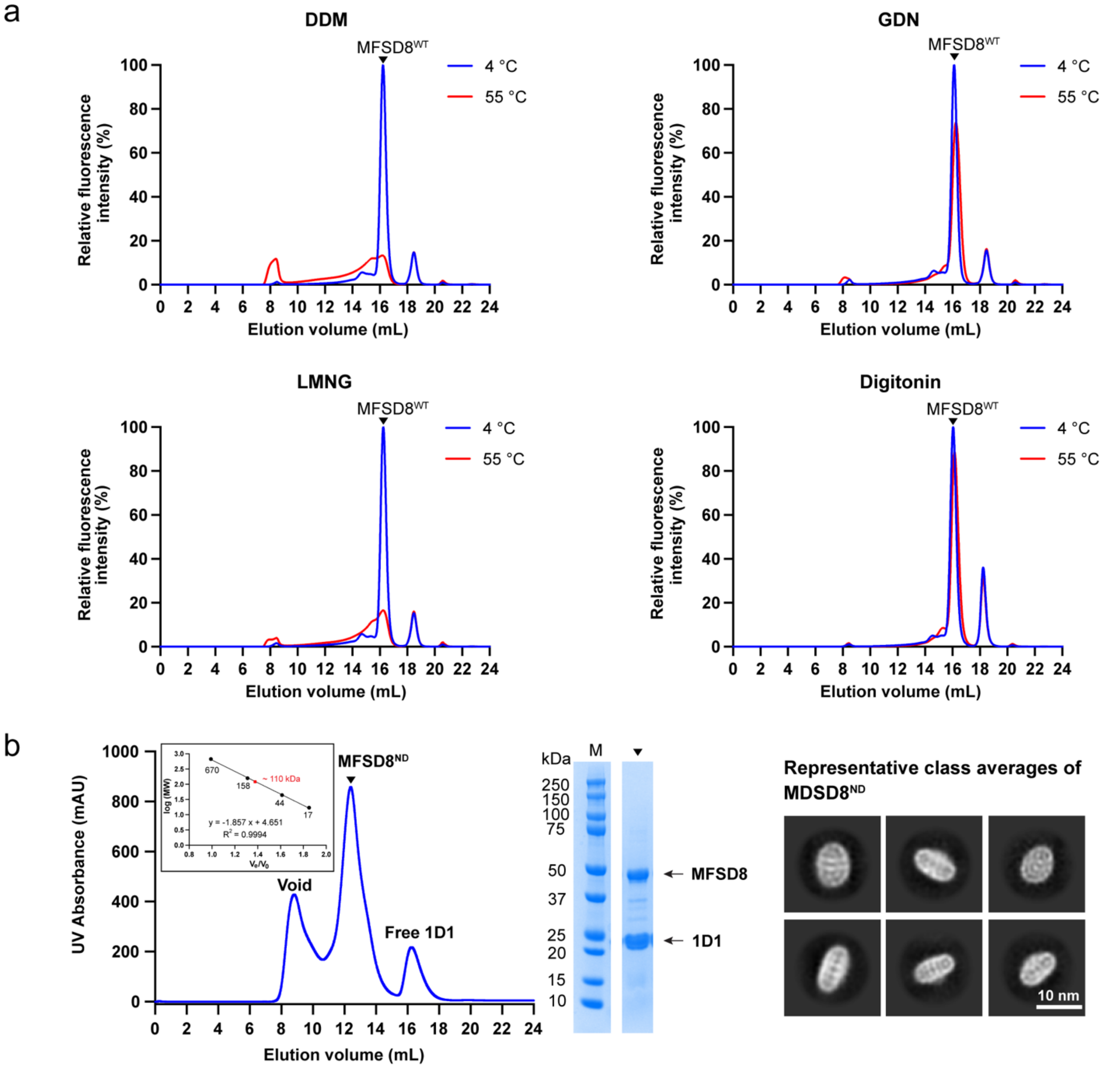


**Supplementary Fig. 2: Purification and nanodisc reconstitution of MFSD8. a.** Screening of detergents suitable for solubilization of stable MFSD8. Fluorescence-detection size-exclusion chromatography (FSEC) profiles of membrane suspensions from cells expressing MFSD8, solubilized in 1% detergent (DDM, GDN, LMNG, or digitonin) at 4 °C (blue), show extraction of relatively monodisperse MFSD8 under different conditions. Comparison of the relative thermostability of solubilized lysates after heat treatment at 55 °C for 15 min (red) suggests that digitonin and GDN micelles confer better thermostability to MFSD8 compared to DDM and LMNG, with digitonin also yielding higher amounts even after heat treatment. Percentage fluorescence intensities of the peaks corresponding to 55 °C heat-treated samples are shown relative to the peaks of the samples at 4 °C, with each detergent normalized independently. All samples shown in panel **a** were analyzed on a Superose 6 Increase 10/300 GL column. **b.** Purification of MFSD8-containing nanodisc (MFSD8$^{ND}$). Left: Size-exclusion chromatogram (SEC) of MFSD8 reconstituted into MSP1D1 nanodiscs, purified on a Superdex 200 Increase 10/300 GL column, shows that $MFSD8^{ND}$ elutes at 12.4 mL, corresponding to an approximate molecular weight of 110 kDa. A standard calibration plot highlighting the ratio of $MFSD8^{ND}$ elution volume to void volume (Ve/Vo) of the column is shown in the inset. The peak fraction (black arrow) from the SEC step was analyzed by SDS-PAGE to assess the homogeneity of reconstituted MFSD8, revealing two conspicuous bands running at sizes corresponding to MFSD8 (~58 kDa) and MSP1D1 (~25 kDa), as determined using protein molecular weight markers (M) as reference. Right: Representative cryo-EM 2D class averages of the $MFSD8^{ND}$ showing poorly resolved TMs of MFSD8.

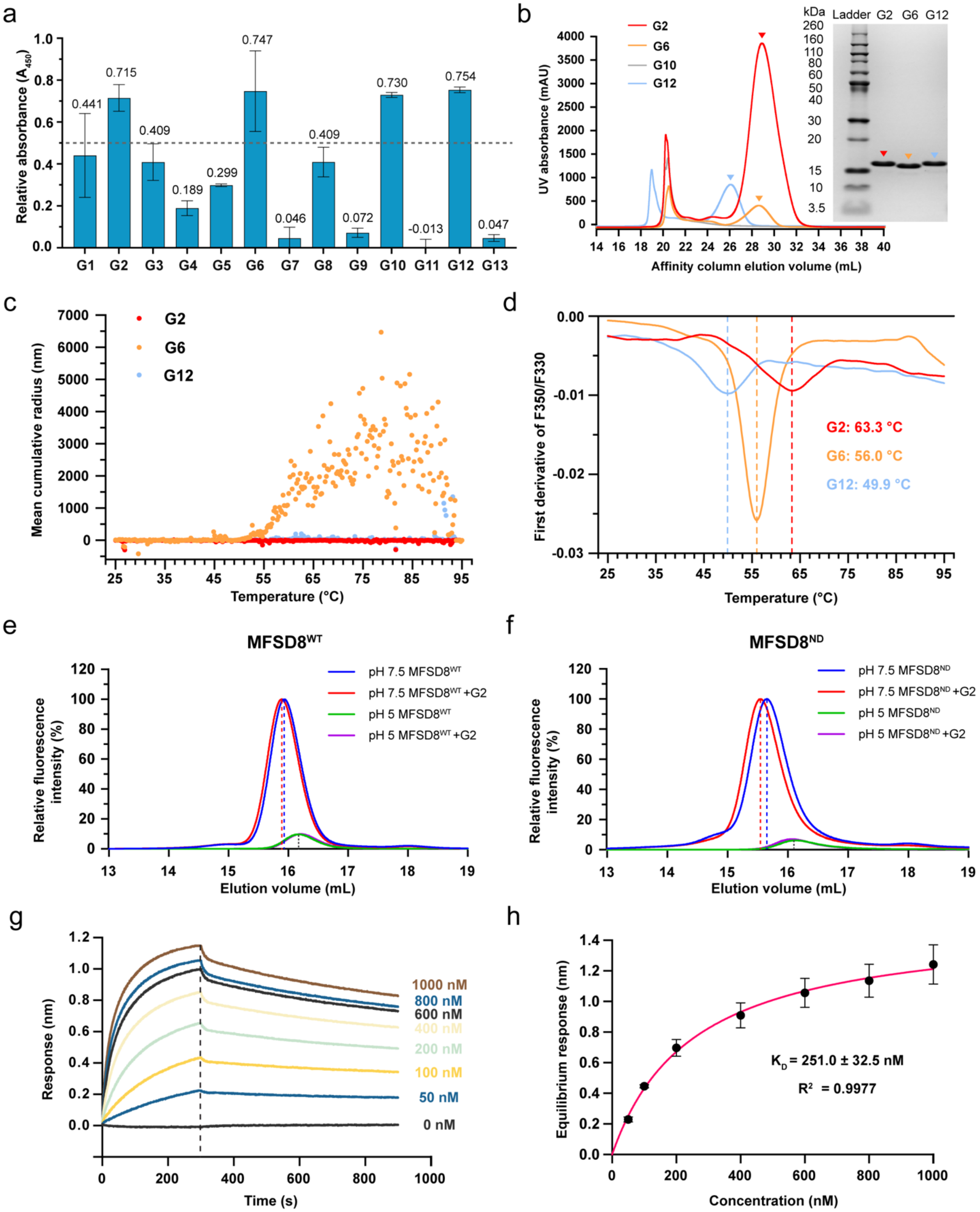

a
Relative absorbance ($A_{450}$)
1.0
0.8
0.6
0.4
0.2
0.0
0.441
0.715
0.409
0.189
0.299
0.747
0.046
0.409
0.072
0.730
-0.013
0.754
0.047
G1 G2 G3 G4 G5 G6 G7 G8 G9 G10 G11 G12 G13
b
UV absorbance (mAU)
4000
3500
3000
2500
2000
1500
1000
500
0
14 16 18 20 22 24 26 28 30 32 34 36 38 40
Affinity column elution volume (mL)
G2
G6
G10
G12
kDa Ladder G2 G6 G12
260
160
110
80
60
50
40
30
20
15
10
3.5
c
Mean cumulative radius (nm)
7000
6000
5000
4000
3000
2000
1000
0
25 35 45 55 65 75 85 95
Temperature (°C)
G2
G6
G12
d
First derivative of F350/F330
0.00
-0.01
-0.02
-0.03
25 35 45 55 65 75 85 95
Temperature (°C)
G2: 63.3 °C
G6: 56.0 °C
G12: 49.9 °C
e
$MFSD8^{WT}$
Relative fluorescence intensity (%)
120
100
80
60
40
20
0
13 14 15 16 17 18 19
Elution volume (mL)
pH 7.5 $MFSD8^{WT}$
pH 7.5 $MFSD8^{WT}$ +G2
pH 5 $MFSD8^{WT}$
pH 5 $MFSD8^{WT}$ +G2
f
$MFSD8^{ND}$
Relative fluorescence intensity (%)
120
100
80
60
40
20
0
13 14 15 16 17 18 19
Elution volume (mL)
pH 7.5 $MFSD8^{ND}$
pH 7.5 $MFSD8^{ND}$ +G2
pH 5 $MFSD8^{ND}$
pH 5 $MFSD8^{ND}$ +G2
g
Response (nm)
1.2
1.0
0.8
0.6
0.4
0.2
0.0
0 200 400 600 800 1000
Time (s)
1000 nM
800 nM
600 nM
400 nM
200 nM
100 nM
50 nM
0 nM
h
Equilibrium response (nm)
1.4
1.2
1.0
0.8
0.6
0.4
0.2
0.0
0 200 400 600 800 1000
Concentration (nM)
$K_D$ = 251.0 ± 32.5 nM
$R^2$ = 0.9977

**Supplementary Fig. 3: Identification of MFSD8-specific nanobodies.** **a.** ELISA of nanobodies against $MFSD8^{ND}$ identified by phage display screening. Background-subtracted absorbance at 450 nm ($A_{450}$) was used to select nanobodies that are specific to MFSD8. For each nanobody, $A_{450}$ measured against empty MSP1D1 nanodiscs was subtracted from that measured against $MFSD8^{ND}$. Values are presented as the mean ± SD of two technical replicates (n=2). The horizontal dashed line represents a value that is ten times the background, and four nanobodies with $A_{450}$ above this were shortlisted for further biophysical characterization. **b.** Purification of shortlisted MFSD8 nanobodies. Comparison of $Ni^{2+}$-affinity chromatograms of G2, G6, G10, and G12 nanobodies purified on a HisTrap column shows varying nanobody yields, with no G10. Peak fractions (indicated by inverted triangles) corresponding to G2, G6, and G12, analyzed by SDS-PAGE, show pure, homogeneous bands for all three nanobodies at the expected molecular weight (16 kDa). **c.** Dynamic light scattering (DLS) analysis of purified G2, G6, and G12 showed G6 aggregation with increasing temperature. The mean cumulative radius from three replicate measurements (n = 3) is plotted as a function of temperature. **d.** Nano-differential scanning fluorimetry (nano-DSF) analysis of G2, G6, and G12 shows that G2 is the most thermostable nanobody. The ratio of the mean first derivative of the fluorescence (F350/F330) from three replicate measurements (n = 3) is plotted as a function of temperature. The thermal-transition inflection points (Tm) for G2 (63.3 °C), G6 (56.0 °C), and G12 (49.9 °C) are indicated by dashed lines. **e.** Assessment of complex formation between G2 and $MFSD8^{WT}$ in digitonin micelles at pH 5 and 7.5 by monitoring GFP fluorescence intensity of $MFSD8^{WT}$ using FSEC shows no discernible shift in the peak position of $MFSD8^{WT}$, indicating no stable complex. In addition, the relative fluorescence intensity comparison shows both poor yield and a smaller-than-expected protein size at pH 5 compared to pH 7.5. **f.** Assessment of complex formation between G2 and $MFSD8^{ND}$ shows a 0.15 mL shift in the $MFSD8^{ND}$ peak position, corresponding to the size of a single G2 nanobody, at pH 7.5 but not at pH 5. Similar to MFSD8 in micelles, $MFSD8^{ND}$ also shows both poor yield and a smaller-than-expected protein size at pH 5 compared to pH 7.5. The plots in panels **e** and **f** show the percentage relative GFP fluorescence intensity of MFSD8 with and without G2 at pH 5 and pH 7.5, normalized to the maximum value of the MFSD8 elution peak at pH 7.5 set to 100%. These results indicate that MFSD8 is relatively more stable at pH 7.5 compared to pH 5, and that it forms a relatively stable complex with G2 at pH 7.5 when reconstituted in a nanodisc. **g.** Concentration response of G2 binding to $MFSD8^{ND}$ analyzed as a function of time (s) in a bio-layer interferometry (BLI) experiment suggests a G2 concentration-dependent increase in response. To monitor binding, His-tagged G2 was immobilized on Anti-Penta-His (HIS1K) biosensors and incubated for 300 s with a concentration gradient of $MFSD8^{ND}$ (0-1,000 nM) followed by dissociation in TBS buffer for 600 s. The vertical dashed line indicates the transition from association to dissociation phase. Only a representative of the association and dissociation traces from three replicates is shown. **h.** Binding affinity of G2 to $MFSD8^{ND}$ was determined using BLI by plotting equilibrium responses at the indicated G2 concentrations. The points on the plot represent the mean ± SD from three independent experiments (n = 3), and the curve indicates a nonlinear regression fit of the mean equilibrium responses using a one-site specific binding model with an $R^2$ of 0.99. The mean (n = 3) $K_D$ of $MFSD8^{ND}$-G2 complex is 251.0 ± 32.5 nM.

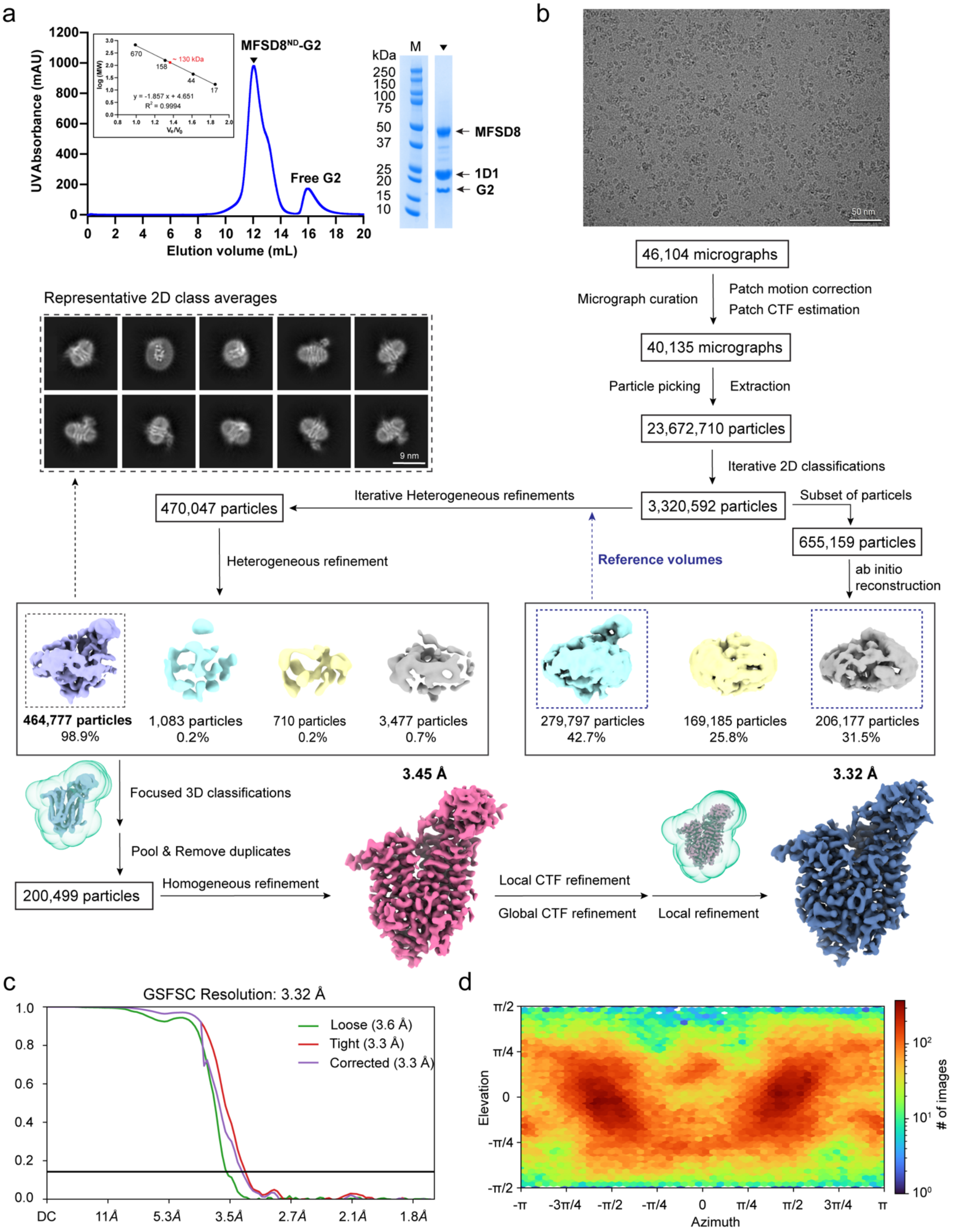
a
UV Absorbance (mAU)
1200
1000
800
600
400
200
0
0 2 4 6 8 10 12 14 16 18 20
Elution volume (mL)
MFSD8$^{ND}$-G2
Free G2
log (MW)
3.0
2.5
2.0
1.5
1.0
0.5
0.0
0.8 1.0 1.2 1.4 1.6 1.8 2.0
$V_e/V_0$
670
158
~ 130 kDa
44
17
$y = -1.857 x + 4.651$
$R^2 = 0.9994$
kDa
M
250
150
100
75
50
37
25
20
15
10
MFSD8
1D1
G2
b
50 nm
46,104 micrographs
Micrograph curation
Patch motion correction
Patch CTF estimation
40,135 micrographs
Particle picking
Extraction
23,672,710 particles
Iterative 2D classifications
3,320,592 particles
Subset of particels
655,159 particles
ab initio reconstruction
279,797 particles 42.7%
169,185 particles 25.8%
206,177 particles 31.5%
Reference volumes
Iterative Heterogeneous refinements
470,047 particles
Heterogeneous refinement
464,777 particles 98.9%
1,083 particles 0.2%
710 particles 0.2%
3,477 particles 0.7%
Representative 2D class averages
9 nm
Focused 3D classifications
Pool & Remove duplicates
200,499 particles
Homogeneous refinement
3.45 Å
Local CTF refinement
Global CTF refinement
Local refinement
3.32 Å
c
GSFSC Resolution: 3.32 Å
1.0
0.8
0.6
0.4
0.2
0.0
DC 11Å 5.3Å 3.5Å 2.7Å 2.1Å 1.8Å
Loose (3.6 Å)
Tight (3.3 Å)
Corrected (3.3 Å)
d
Elevation
π/2
π/4
0
-π/4
-π/2
-π -3π/4 -π/2 -π/4 0 π/4 π/2 3π/4 π
Azimuth
# of images
$10^2$
$10^1$
$10^0$

**Supplementary Fig. 4: Cryo-EM sample preparation and data processing of the $MFSD8^{ND}$-G2 complex. a.** Purification of the $MFSD8^{ND}$-G2 complex. Left: Size-exclusion chromatogram of the $MFSD8^{ND}$-G2 complex purified on a Superdex 200 Increase 10/300 GL column shows an elution peak at 12.1 mL corresponding to an approximate molecular weight of 130 kDa, suggesting a stable complex. The molecular weight of $MFSD8^{ND}$, which elutes at 12.4 mL, is ~110 kDa (Suppl. Fig. 2b). A standard calibration plot highlighting the ratio of $MFSD8^{ND}$-G2 complex elution volume to void volume (Ve/Vo) of the column is shown in the inset. Although we observed a trailing hump corresponding to $MFSD8^{ND}$ alone in our complex SEC, we used only the peak fraction (black arrow) from the SEC step for cryo-EM sample preparation. Before cryo-EM sample preparation, the fractions from the SEC step were analyzed by SDS-PAGE to monitor homogeneity of the reconstituted MFSD8, revealing three conspicuous bands running at sizes corresponding to MFSD8 (~58 kDa), MSP1D1 (~25 kDa), and G2 (~16 kDa), as determined by protein molecular weight markers (M) as a reference. **b.** Single-particle cryo-EM data-processing workflow for the $MFSD8^{ND}$-G2 complex. A representative cryo-EM micrograph, selected 2D and 3D class averages, and global masks used for focused 3D classification and local refinement are shown, along with the major data-processing steps leading to the final reconstruction. A detailed description of data collection and image processing is provided in the Methods. **c.** The gold standard Fourier shell correlation (GSFSC) curves for the final $MFSD8^{ND}$-G2 cryo-EM reconstruction show a nominal global resolution of 3.32 Å. The horizontal black line represents the FSC = 0.143 threshold. **d.** Angular particle distribution plot of the final $MFSD8^{ND}$-G2 cryo-EM reconstruction, with the color scale indicating the number of particles per angular bin.

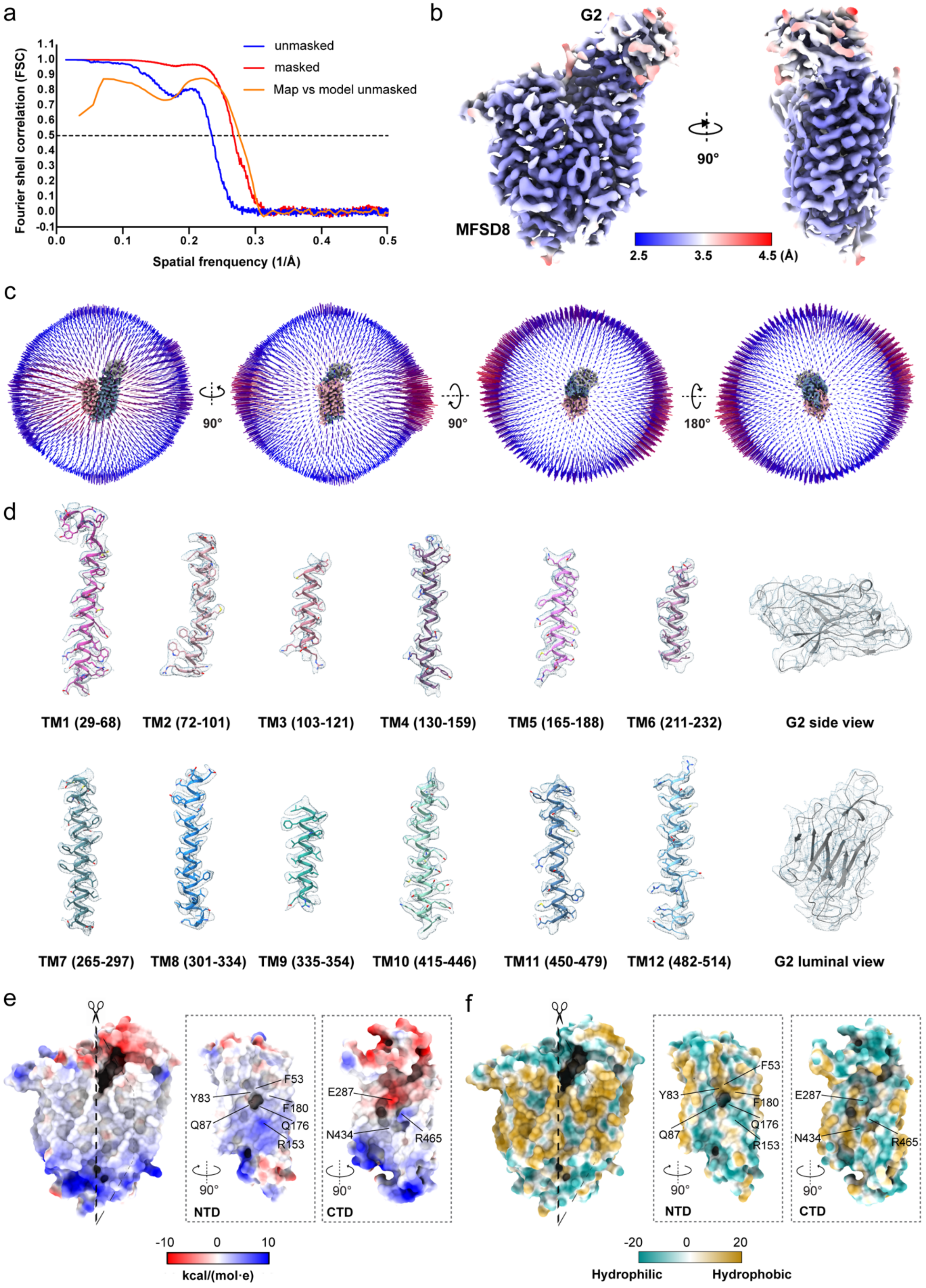


a
Fourier shell correlation (FSC)
1.1
1.0
0.9
0.8
0.7
0.6
0.5
0.4
0.3
0.2
0.1
0.0
-0.1
0.0
0.1
0.2
0.3
0.4
0.5
Spatial frenquency (1/Å)
unmasked
masked
Map vs model unmasked
b
G2
MFSD8
90°
2.5
3.5
4.5 (Å)
c
90°
90°
180°
d
TM1 (29-68)
TM2 (72-101)
TM3 (103-121)
TM4 (130-159)
TM5 (165-188)
TM6 (211-232)
G2 side view
TM7 (265-297)
TM8 (301-334)
TM9 (335-354)
TM10 (415-446)
TM11 (450-479)
TM12 (482-514)
G2 luminal view
e
F53
Y83
F180
Q87
Q176
R153
90°
NTD
E287
N434
R465
90°
CTD
-10
0
10
kcal/(mol·e)
f
F53
Y83
F180
Q87
Q176
R153
90°
NTD
E287
N434
R465
90°
CTD
-20
0
20
Hydrophilic
Hydrophobic

**Supplementary Fig. 5: Cryo-EM map quality, model building, and physicochemical properties of MFSD8. a.** Model-to-map FSC curves for cross-validation show agreement between the refined atomic model and the experimental cryo-EM density map of the $MFSD8^{ND}$-G2 complex. The dashed line represents the $FSC_{0.5}$ threshold. **b.** The final $MFSD8^{ND}$-G2 cryo-EM reconstruction colored according to estimated local resolution. **c.** Angular distribution of $MFSD8^{ND}$-G2 particles used in the final reconstruction. **d.** Fitting of the secondary structure elements of MFSD8 to its cryo-EM density map. **e.** Surface representation of MFSD8 colored by electrostatic surface potential, contoured from negative (red) to positive (blue), as indicated by the scale in kcal $mol^{-1}$ $e^{-1}$. The insets in dashed boxes show rotated views of the central cavity from the NTD and CTD, suggesting that luminal access to the central site is lined with acidic residues, while the central cavity itself is relatively neutral to positive, and the cytosolic face of the protein is lined with basic residues. The amino acids lining the central cavity are labeled. **f.** Surface representation of MFSD8 colored by amino acid hydropathy, ranging from hydrophilic (cyan) to hydrophobic (gold). The insets in dashed boxes show rotated views of the central cavity from the NTD and CTD, suggesting that luminal access to the central site is lined with hydrophobic residues, especially from the NTD, while cytosolic access is relatively hydrophilic. The amino acids that are common in $Cl^{-}$- and NPPB-binding sites are labeled.

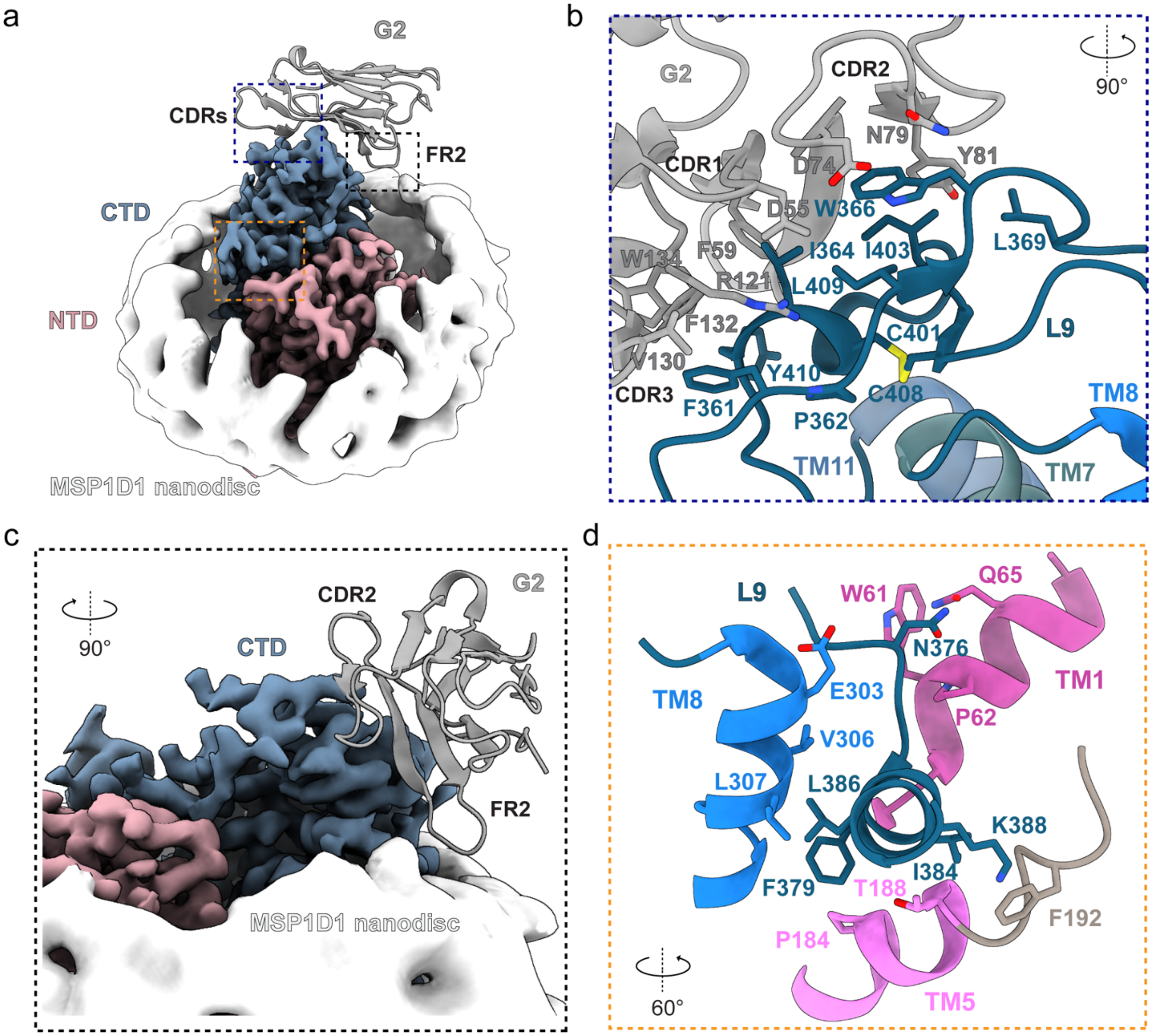


**Supplementary Fig. 6: Interactions that stabilize the $MFSD8^{ND}$-G2 complex. a.** Tilted side view of the cryo-EM map highlighting interactions between CDRs of G2 and the luminal loop (L9) of $MFSD8^{WT}$ (dark blue dashed box), FR2 of G2 and the MSP1D1 nanodisc (black dashed box), and L9 and TMs in MFSD8 (orange dashed box). The highlighted regions are detailed in the subsequent panels. **b.** L9-G2 interface, with amino acids involved in interactions between L9 of MFSD8 and CDR1-3 of G2 highlighted, suggests that the L9-G2 interface is stabilized by a network of hydrogen-bonding, cation-π, and hydrophobic stacking interactions. **c.** The G2-nanodisc interface forms through interaction between the framework region FR2 in G2 and MSP1D1 in the nanodisc. As the local resolution of this interface is poor in our cryo-EM map (Suppl. Fig. 5b), we did not model amino acid side chains in this region. **d.** L9-TM interface is formed by the luminal ends of TM1, TM5, and TM8 with L9. The amino acids that stabilize the L9-TM interface and position L9 between NTD and CTD are highlighted.

a

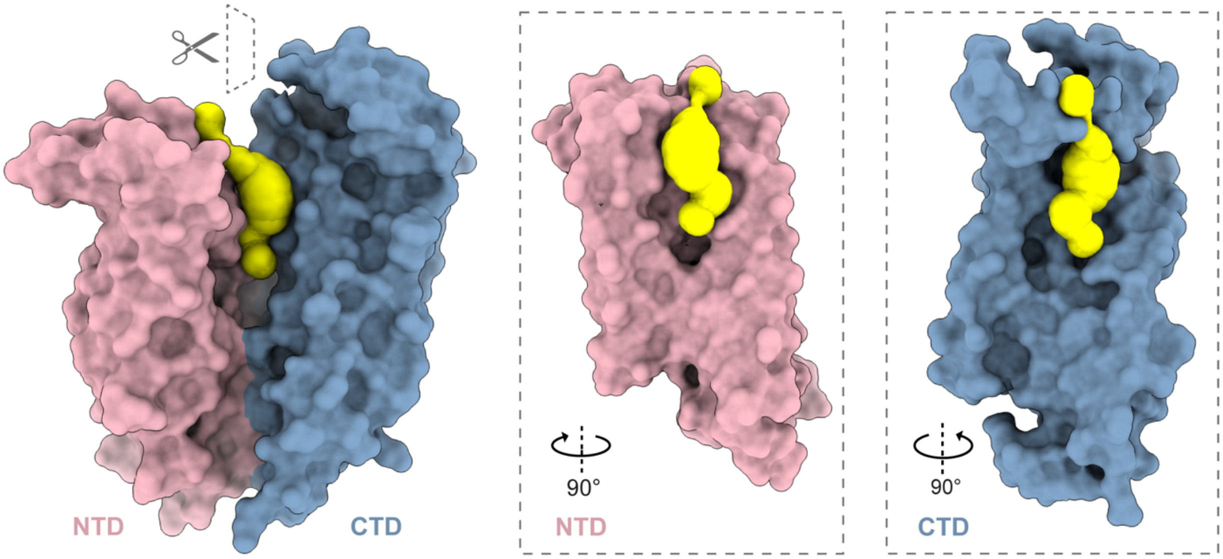


**Supplementary Fig. 7: CAVER-identified tunnels in MFSD8. a.** Surface representation of MFSD8 with TM2, TM11, and L9 hidden for clarity, showing the tunnel (yellow) identified by CAVER that extends from the luminal face to only the central site of MFSD8. The insets in dashed boxes show rotated views of the central cavity from NTD (pink) and CTD (Teal), with the amino acids that obstruct the tunnel as it traverses beyond the central site to the cytoplasmic side of the protein highlighted.

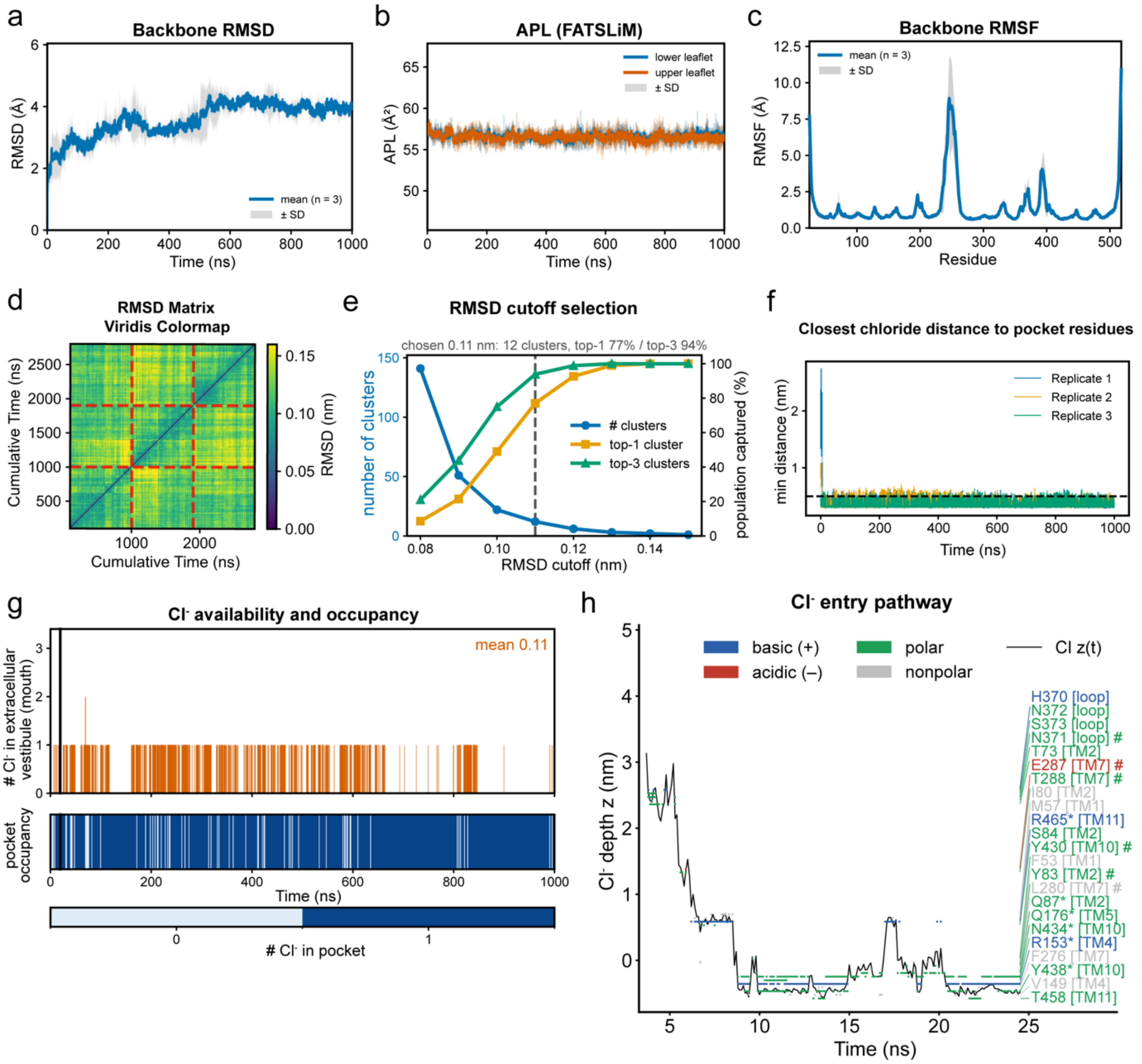


**Supplementary Fig. 8: MD simulation of G2-free MFSD8 structure.** **a.** MFSD8 backbone RMSD over time across the simulation performed using the experimental MFSD8 structure after removal of coordinates for the G2 nanobody from the model. The structure at the beginning of the simulation (0th ns) was used as the reference for calculating the backbone RMSD. **b.** Area per lipid (APL) of the upper and lower membrane leaflets over the simulation time, calculated using FATSLiM. **c.** Root mean square fluctuation (RMSF) of MFSD8 residues. Coincidentally, the cryo-EM map density for regions with RMSF >5 Å is extremely poor, preventing reliable modeling of the N-term, C-term, and L6 of MFSD8 and suggesting their inherent flexibility. **d.** Pairwise RMSD matrix calculated (Viridis) from the concatenated 100-1000 ns of three replicates (901 frames per replicate, 1 ns spacing). The red dashed line marks the replicate boundaries, and colors encode MFSD8 backbone RMSD (nm) between every pair of frames. **e.** RMSD-cutoff screen for GROMOS clustering of the transmembrane helix backbone of MFSD8. Number of clusters (blue, left axis) and the fraction of frames captured by the top-1 (orange) and top-3 (green) clusters (right axis) as a function of RMSD cutoff are shown. The chosen cutoff of 0.11 nm, marked as a dashed vertical line, yields 12 clusters. **f.** The closest chloride distance to binding pocket residues across the simulation time suggests that, in all three replicates, chloride enters the central pocket within the first 20 ns. The dashed horizontal line marks the 0.5 nm threshold. **g.** Representative chloride availability and binding pocket occupancy over simulation time (Replicate 1). The top panel shows the availability of chloride ions that are near the extracellular side of the binding pocket (within 1 nm of any pocket residues) but have not yet occupied the binding pocket. The bottom panel shows the occupancy (number of chloride ions) in the binding pocket. **h.** Representative chloride entry pathway (Replicate 1) over its entry window (~3.7-24.5 ns). All residues contacted by $Cl^-$ are highlighted, with interaction time marked as fragmented bars. The black trace line shows the $Cl^-$ depth along the z-axis. Binding pocket residues are marked with an asterisk (*), and the residues that are not part of an interacting pair are marked with a hash (#).

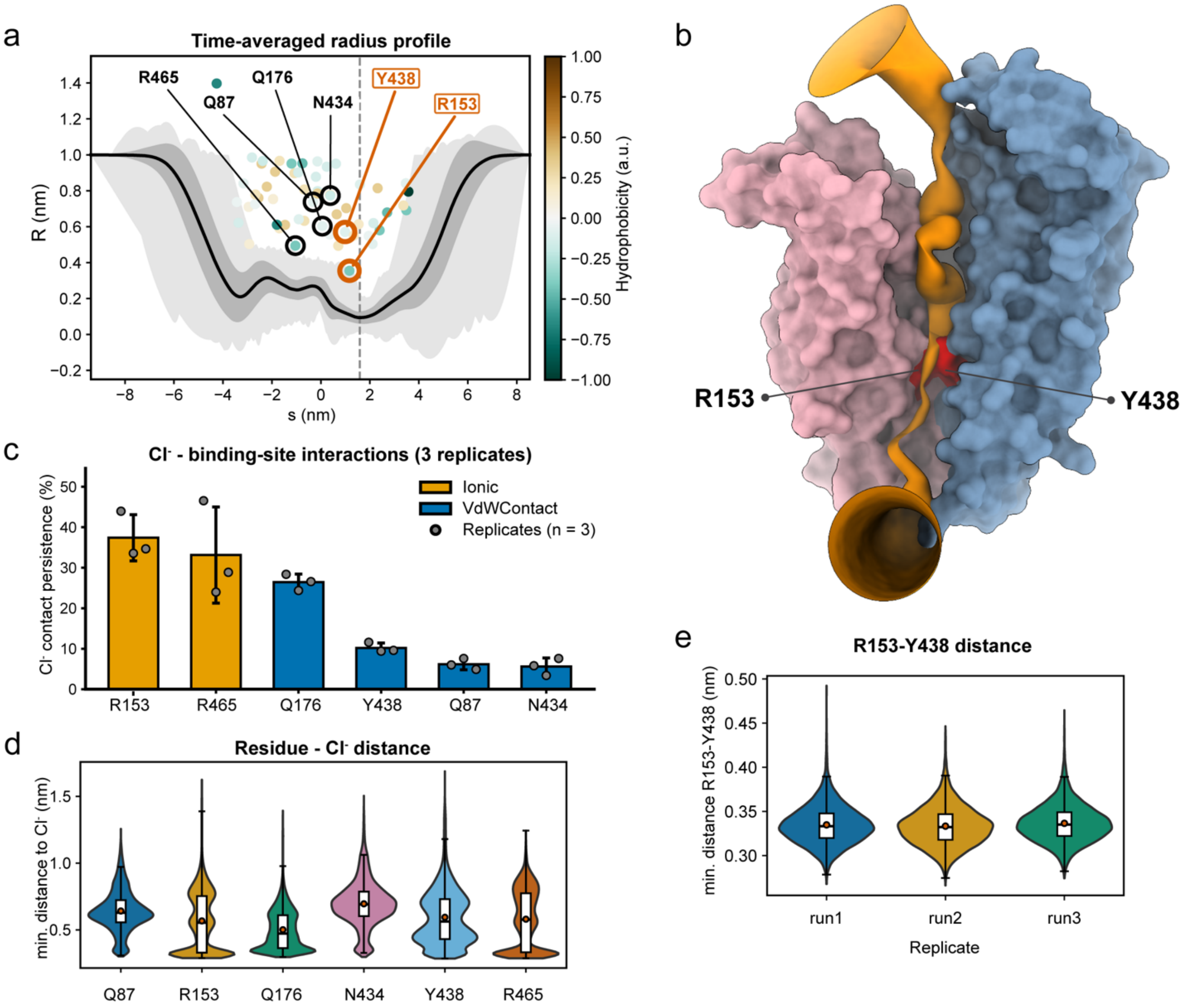


**Supplementary Fig. 9: Trajectory of the chloride pore and $Cl^-$-binding site determined by MD simulation.** **a.** The radius along the time-averaged pore in G2-free MFSD8. The mean pore radius R as a function of pathway arc-length s is shown as a black line. The standard deviation is shown as the dark grey band, while the minimum and maximum values are shown as the light grey band. The pore-facing residues are shown as dots and colored by hydrophobicity. The $Cl^-$-binding site residues are labeled. The vertical dashed line indicates the narrowest position along the pore, with the interacting amino acid pair at the narrowest constriction (R153 and Y438) highlighted in vermilion. **b.** Time-averaged pore profile of G2-free MFSD8. The orange surface represents pore dimensions based on the MD trajectories using the Channel Annotation Package (CHAP). The narrowest constriction pair formed by R153 and Y438 is shown in red and labeled. **c.** Non-covalent interactions between chloride ions and MFSD8 binding pocket residues across the three replicates for the G2-free MFSD8. Bars show the mean contact persistence and filled grey circles mark persistence from individual replicates. **d.** Distribution of distance between the resident chloride ion and all binding pocket residues. The minimum distance between the amino acids and chloride for each frame across all replicates. Each violin-box plot shows the pooled distances from three replicates. **e.** Distribution of distance between R153 and Y438. The minimum distance between R153 and Y438 was calculated for each frame and across all three replicate simulations using the G2-free MFSD8 model. The violin-box plot compares the pooled distances from the three replicates.

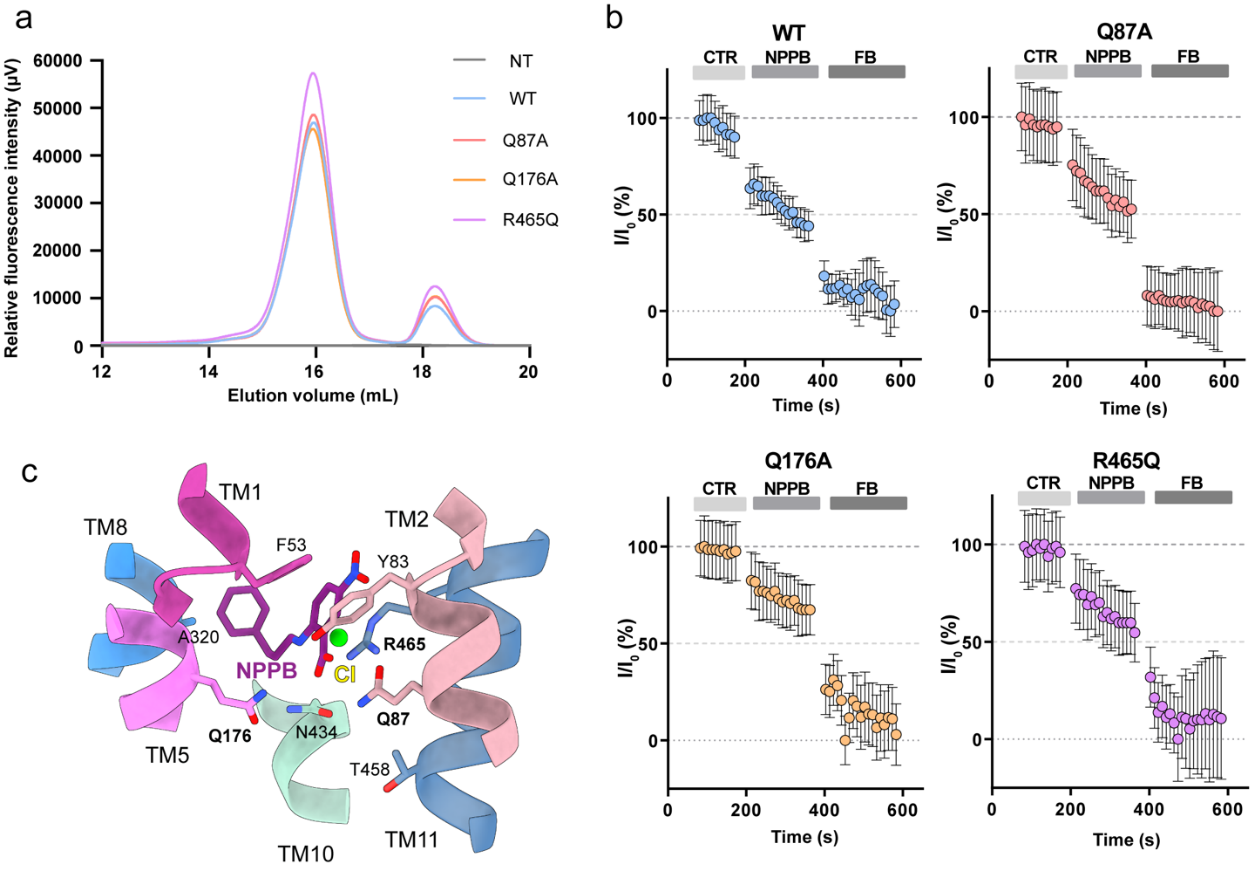


**Supplementary Fig. 10: Analysis of the effect of $Cl^-$-binding site mutations on expression and function. a.** FSEC-based expression comparison of $MFSD8^{WT}$ and the mutants Q87A, Q176A, and R465Q. GFP fluorescence intensity plotted as a function of elution volume suggests that mutant expression levels are comparable to those of $MFSD8^{WT}$. **b.** Time courses of NPPB inhibition of $Cl^-$ conductance in cells expressing $MFSD8^{WT}$ and the mutants Q87A, Q176A, and R465Q at pH 5.8 ($MFSD8^{WT}$, n = 61; Q87A, n = 35; Q176A, n = 32; R465Q, n = 29) show reduced inhibition in mutants compared to $MFSD8^{WT}$, with the most pronounced effect in Q176A. Currents were elicited by 350 ms depolarizing steps from -90 to +60 mV, repeated every 5 s. Current amplitudes measured during 20 μM NPPB application (I) were normalized to the corresponding baseline currents before NPPB addition ($I_0$). CTR: control; FB: full block. **c.** The view of the central common $Cl^-$ (yellow) and NPPB (purple) site from the plane of the membrane suggests that the $Cl^-$ site overlaps with the site for the charged nitrobenzoate of NPPB and is surrounded by polar hydrophilic amino acids (Q87, Q176, N434, T458, and R465). The uncharged phenyl propylamine moiety of NPPB is positioned such that its amine group is closer to Q176 and N434, while the phenyl ring extends into a hydrophobic pocket formed by F53 and A320.

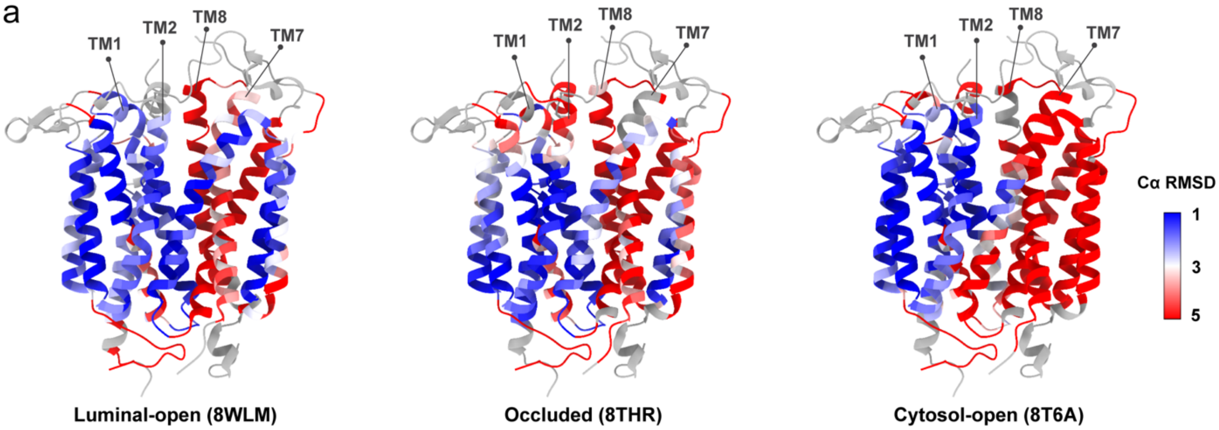


**Supplementary Fig. 11: Conformational comparison with other MFS fold proteins. a.** Comparison of the MFSD8 structure with VMAT2 structures in three different conformations suggests that the cryo-EM structure of MFSD8 is in a luminal-open conformation. Experimentally determined human VMAT2 structures in luminal-open (PDB 8WLM), occluded (PDB 8THR), and cytosol-open (PDB 8T6A) states were superimposed onto the experimentally determined MFSD8 structure, which was colored according to per-residue Cα root-mean-square deviation (RMSD) derived from the superposition. The luminal ends of TM1, TM2, TM7, and TM8 are labeled to highlight that the position of these elements, which come together during a transport cycle, matches the luminal-open state more than the occluded state of VMAT2.

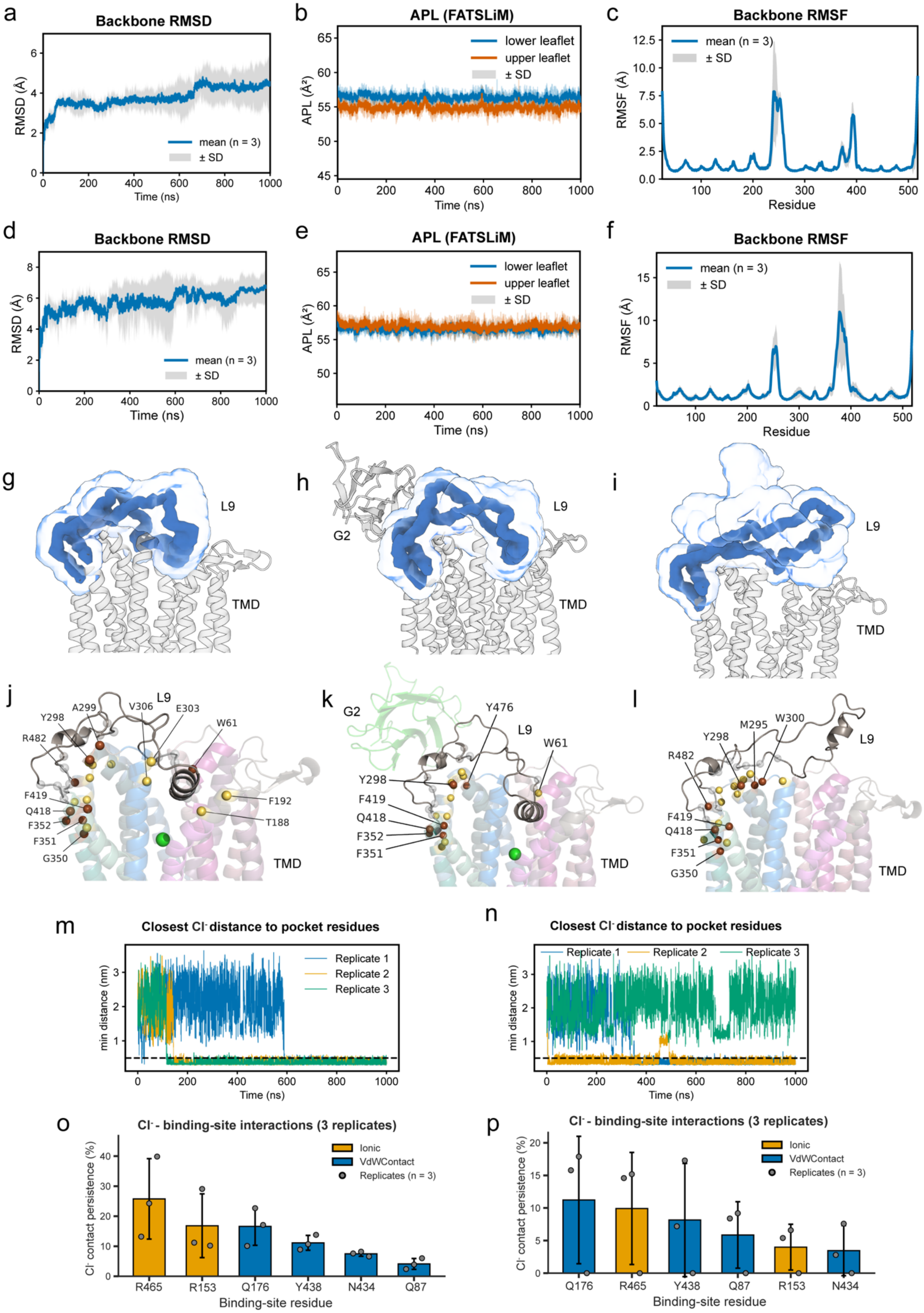

a
Backbone RMSD
RMSD (Å)
0 2 4 6
mean (n = 3)
± SD
0 200 400 600 800 1000
Time (ns)

b
APL (FATSLiM)
APL (Å²)
45 50 55 60 65
lower leaflet
upper leaflet
± SD
0 200 400 600 800 1000
Time (ns)

c
Backbone RMSF
RMSF (Å)
0.0 2.5 5.0 7.5 10.0 12.5
mean (n = 3)
± SD
100 200 300 400 500
Residue

d
Backbone RMSD
RMSD (Å)
0 2 4 6 8
mean (n = 3)
± SD
0 200 400 600 800 1000
Time (ns)

e
APL (FATSLiM)
APL (Å²)
50 55 60 65
lower leaflet
upper leaflet
± SD
0 200 400 600 800 1000
Time (ns)

f
Backbone RMSF
RMSF (Å)
0 5 10 15
mean (n = 3)
± SD
100 200 300 400 500
Residue

g
L9
TMD

h
G2
L9
TMD

i
L9
TMD

j
L9
A299
V306
E303
Y298
W61
R482
F419
Q418
F352
F351
G350
F192
T188
TMD

k
G2
Y476
L9
W61
Y298
F419
Q418
F352
F351
TMD

l
W300
M295
Y298
R482
L9
F419
Q418
F351
G350
TMD

m
Closest $Cl^-$ distance to pocket residues
min distance (nm)
1 2 3
Replicate 1
Replicate 2
Replicate 3
0 200 400 600 800 1000
Time (ns)

n
Closest $Cl^-$ distance to pocket residues
min distance (nm)
1 2 3
Replicate 1
Replicate 2
Replicate 3
0 200 400 600 800 1000
Time (ns)

o
$Cl^-$ - binding-site interactions (3 replicates)
$Cl^-$ contact persistence (%)
0 10 20 30 40
Ionic
VdWContact
Replicates (n = 3)
R465 R153 Q176 Y438 N434 Q87
Binding-site residue

p
$Cl^-$ - binding-site interactions (3 replicates)
$Cl^-$ contact persistence (%)
0 5 10 15 20
Ionic
VdWContact
Replicates (n = 3)
Q176 R465 Y438 Q87 R153 N434
Binding-site residue

**Supplementary Fig. 12: MD simulation of the MFSD8-G2 complex and AlphaFold model of MFSD8.** **a.** MFSD8 backbone RMSD over time across the simulation performed using the experimental MFSD8-G2 complex structure. **b.** Area per lipid (APL) of the upper and lower membrane leaflets over the simulation time using the MFSD8-G2 complex structure, calculated with FATSLiM. **c.** Root mean square fluctuation (RMSF) of amino acids of the MFSD8-G2 complex. **d.** Backbone RMSD over time across the simulation performed using the AlphaFold-predicted MFSD8 structure (AF-MFSD8). **e.** Area per lipid (APL) of the upper and lower membrane leaflets over the AF-MFSD8 simulation time, calculated using FATSLiM. **f.** Root mean square fluctuation (RMSF) of amino acids of AF-MFSD8. **g-i.** Population-weighted L9 occupancy maps for the three systems: G2-free MFSD8, the MFSD8-G2 complex, and AF-MFSD8. For each system, the loop backbone of all centroid models was converted to density maps on a shared grid, and the per-centroid density maps were summed, weighting each by its cluster size. The translucent light-blue surface (low contour) shows the full envelope of the loop samples; the opaque dark-blue surface (high contour) shows the high-occupancy core. The largest cluster centroid is drawn as a grey cartoon. High-occupancy contour levels were set per system (0.32, 0.28, and 0.26, respectively). **j-l.** L9-TM interactions analyzed by MD simulation of the three systems: G2-free MFSD8, the MFSD8-G2 complex, and AF-MFSD8. **m, n:** Closest chloride distance to binding pocket residues across the simulation time for the MFSD8-G2 complex and AF-MFSD8, respectively. The dashed horizontal line marks the 0.5 nm threshold. A $Cl^-$ reaches and remains in the pocket in all replicates of the MFSD8-G2 complex and AF-MFSD8 systems except for replicate 3 of the AF-MFSD8 system, where it never stably occupies the pocket.

**o, p:** Non-covalent interactions between chloride ions and MFSD8 binding pocket residues across the three replicates, for the MFSD8-G2 complex and AF-MFSD8, respectively. The persistence of each interaction is shown. Bars represent the mean contact persistence, and filled grey circles mark the persistence from individual replicates.

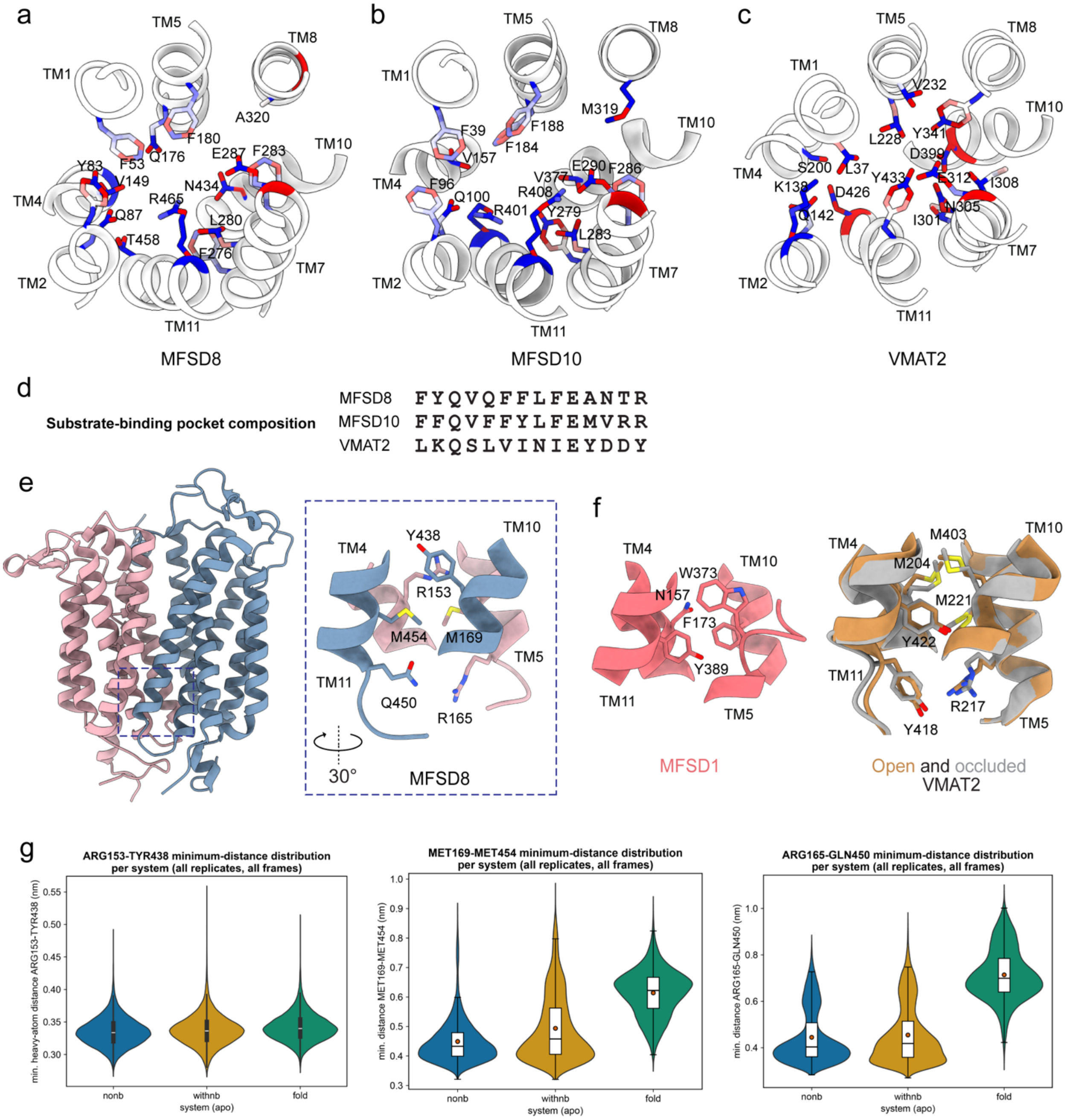



**Supplementary Fig. 13: Comparison of MFSD8 structure with structures of other MFS fold proteins. a-c.** Substrate-binding pockets of MFSD8, MFSD10, and VMAT2, respectively, with amino acids in the central site colored by charge (red, acidic; blue, basic). The experimentally resolved structures of citrate-bound human MFSD10 (PDB 6S4M) and serotonin-bound human VMAT2 (PDB 8WLM) are compared. **d**. A comparison of amino acids at the ligand-binding pockets of MFSD10 and VMAT2 with the predicted $Cl^-$ and NPPB-binding site in MFSD8 shows that the site of MFSD8 is similar to that of MFSD10 with only minor differences. **e**. The predicted cytosolic gates in MFSD8 are positioned by three pairs of amino acids (inset, blue dashed box) that may contribute to cytosolic gate formation, as identified by MD simulations and structure comparison. R153 and Y438 form the narrowest constriction at the base of the central site, followed by two additional pairs (M454-M169 and Q450-R165) located towards the cytosolic side of the protein. **f**. Cytosolic gates in MFSD1 (left) and VMAT2 (right). MFSD1 is colored in salmon. VMAT2 in the luminal open state is shown in yellow, and the occluded state is shown in grey. **g**. Distribution of minimum distance between the three pairs of potential cytosolic gates in MFSD8. The minimum distance between the R153-Y438, M169-M454, and R165-Q450 pairs was calculated for each frame, across three replicates and three model systems. Each violin-box plot shows the pooled distances for a respective pair from all three replicates across the three systems.

**Supplementary Table 1:** Summary of neuronal ceroid lipofuscinosis genes and proteins

| Disease name | Protein | Subcellular localization | Protein function | Disease onset | PDB ID | Reference |
|---|---|---|---|---|---|---|
| **CLN1** | PPT1 (Palmitoyl-protein thioesterase 1) | Lysosomal enzyme | Lysosomal thioesterase that removes long-chain fatty acyl groups, particularly palmitoyl, from S-acylated cysteine residues in proteins | Infantile onset | 3GRO | 1-4 |
| **CLN2** | TPP1 (Tripeptidyl-peptidase 1) | Lysosomal enzyme | Lysosomal serine protease that sequentially removes tripeptides from the free N-termini of peptides and small polypeptides | Late-infantile onset | 3EE6 | 5-7 |
| **CLN3** | CLN3 /Battenin | Lysosomal membrane protein | May mediate chloride and glycerophosphodiester efflux from lysosomes | Juvenile onset | N/A | 8,9 |
| **CLN4** | DNAJC5 (DnaJ homolog subfamily C member 5) | Cytosolic protein | Associate with late endosomal and lysosomal membranes and act as an HSC70 co-chaperone that promotes SNAP-25/SNARE-complex assembly | Adult-onset | 2N04 | 10-12 |
| **CLN5** | Bis(monoacylglycero)phosphate (BMP) synthase | Lysosomal enzyme | Lysosomal transacylase that contributes to bis(monoacylglycero)phosphate (BMP) synthesis | Variant late-infantile or<br>Juvenile onset | 6R99 | 13-15 |
| **CLN6** | CLN6 | Endoplasmic-reticulum membrane protein | ER-resident protein implicated in CLN6-CLN8-mediated trafficking of lysosomal enzymes from ER to Golgi. Precise molecular function is unknown | Late-infantile onset | N/A | 16 |
| **CLN7** | MFSD8 (Major facilitator superfamily domain-containing protein 8) | Lysosomal membrane protein | Putative lysosomal transporter with reported pH-sensitive chloride conductance | Variant late-infantile onset | 12ZB (this study) | 17,18 |
| **CLN8** | CLN8 | Endoplasmic reticulum membrane protein | Glycerophosphoglycerol acyltransferase that glycerophosphoglycerol acyltransferase that converts glycerophosphoglycerol to lysophosphatidylglycerol, an intermediate in BMP biosynthesis | Late-infantile NCL | 9THK | 16,19-21 |

| Disease name | Protein | Subcellular localization | Protein function | Disease onset | PDB ID | Reference |
| --- | --- | --- | --- | --- | --- | --- |
| **CLN10** | Cathepsin D | Lysosomal enzyme | Lysosomal aspartyl protease | Later infantile, juvenile or adult onset | 1LYW | 22-24 |
| **CLN11** | GRN (Progranulin) | Lysosomal enzyme chaperone | Act as cathepsin D chaperone to regulate lysosomal proteolysis | Juvenile or adult onset | 8T8S | 25-27 |
| **CLN12** | ATP13A2 | Lysosomal membrane protein | ATPase that exports polyamines from lysosomes | Teenager or adult onset | 7FJM | 28, 29 |
| **CLN13** | Cathepsin F | Lysosomal enzyme | Lysosomal cysteine protease | Adult-onset | 1M6D | 30-33 |
| **CLN14** | KCTD7 BTB/POZ domain-containing protein | Cytoplasmic protein | Associate with late endosomal and lysosomal membranes and act as substrate adaptor for the CUL3-RING E3 ubiquitin ligase complex that mediates ubiquitination of target proteins including CLN5 and calpains | Infantile or early-childhood onset | 8I79 | 34-37 |

**Supplementary Table 2.** Cryo-EM data collection, processing, and validation statistics

| **MFSD8 (EMDB: 76872) (PDB: 12ZB)** | |
| --- | --- |
| ***Data collection and processing*** | |
| Magnification | 105,000x |
| Voltage (kV) | 300 |
| Data collection mode | Super-resolution |
| Electron exposure (e–/Å2) | 51 |
| Defocus range (µm) | -0.8 to -2.2 |
| Physical Pixel size (Å/pixel) | 0.83 |
| Symmetry imposed | C1 |
| Initial particle images (no.) | 23,672,710 |
| Final particle images (no.) | 200,499 |
| Map resolution (unmasked, Å) at FSC 0.143 | 3.9 |
| Map resolution (masked, Å) at FSC 0.143 | 3.3 |
| ***Refinement*** | |
| Map sharpening B factor ($Å^2$) | -164.5 |
| ***Model composition*** | |
| *Chains* | 2 |
| *Atoms* | 4562 (Hydrogens: 0) |
| *Residues* | Protein: 589, Nucleotide: 0 |
| *Water* | 0 |
| *Ligands* | 0 |
| Bonds (RMSD) | |
| *Length (Å) (# > 4σ)* | 0.003 (0) |
| *Angles (°) (# > 4σ)* | 0.686 (0) |
| MolProbity score | 1.93 |
| Clash score | 7.62 |
| Ramachandran plot (%) | |
| *Outliers* | 0.00 |
| *Allowed* | 4.48 |
| *Favored* | 95.52 |
| Rama-Z (Ramachandran plot Z-score, RMSD) | |
| *whole (N = 581)* | -2.13 (0.32) |
| *helix (N = 353)* | -0.92 (0.26) |
| *sheet (N = 51)* | -2.23 (0.67) |
| *loop (N = 177)* | -1.84 (0.43) |
| Rotamer outliers (%) | 1.87 |
| Cβ outliers (%) | 0.00 |
| Peptide plane (%) | |
| *Cis proline/general* | 0.0/0.0 |
| *Twisted proline/general* | 0.0/0.0 |
| Cα BLAM outliers (%) | 2.44 |
| ADP (B-factors) | |
| *Iso/Aniso (#)* | 4562/0 |
| *Protein (min/max/mean)* | 21.46/122.39/49.85 |
| ***Model vs. Data*** | |
| CC (mask) | 0.85 |
| CC (box) | 0.62 |
| CC (peaks) | 0.61 |
| CC (volume) | 0.80 |

**Supplementary Movie 1:** Chloride entry into MFSD8 (replicate 1). MFSD8 is shown as a cartoon. Chloride ions are drawn as green spheres, and the chloride ion that enters into the MFSD8 is colored orange throughout. The six consensus chloride-interacting residues are shown as a ball-and-stick model. Lipids, water, and potassium ions are omitted for clarity. The full 1 µs trajectory is shown, with the initial 50 ns slowed to follow the entry event.

#### References


1. Vesa, J. *et al.* Mutations in the palmitoyl protein thioesterase gene causing infantile neuronal ceroid lipofuscinosis. *Nature* **376**, 584–587 (1995).

2. Verkruyse, L. A. & Hofmann, S. L. Lysosomal targeting of palmitoyl-protein thioesterase. *J. Biol. Chem.* **271**, 15831–15836 (1996).

3. Camp, L. A. & Hofmann, S. L. Purification and properties of a palmitoyl-protein thioesterase that cleaves palmitate from H-Ras. *J. Biol. Chem.* **268**, 22566–22574 (1993).

4. Dobrovetsky, E. et al. Human palmitoyl-protein thioesterase 1. Protein Data Bank https://doi.org/10.2210/pdb**3GRO**/pdb (2009).

5. Lin, L., Sohar, I., Lackland, H. & Lobel, P. The Human CLN2 Protein/Tripeptidyl-Peptidase I Is a Serine Protease That Autoactivates at Acidic pH. *J. Biol. Chem.* **276**, 2249–2255 (2001).

6. Ezaki, J., Takeda-Ezaki, M. & Kominami, E. Tripeptidyl Peptidase I, the Late Infantile Neuronal Ceroid Lipofuscinosis Gene Product, Initiates the Lysosomal Degradation of Subunit c of ATP Synthase. *J. Biochem. (Tokyo)* **128**, 509–516 (2000).

7. Pal, A. *et al.* Structure of Tripeptidyl-peptidase I Provides Insight into the Molecular Basis of Late Infantile Neuronal Ceroid Lipofuscinosis. *J. Biol. Chem.* **284**, 3976–3984 (2009).

8. Wang, Y. *et al.* CLN3 mediates chloride efflux from lysosomes. *Neuron* **114**, 868-883.e7 (2026).

9. Laqtom, N. N. *et al.* CLN3 is required for the clearance of glycerophosphodiesters from lysosomes. *Nature* **609**, 1005–1011 (2022).

10. Sharma, M., Burré, J. & Südhof, T. C. CSPα promotes SNARE-complex assembly by chaperoning SNAP-25 during synaptic activity. *Nat. Cell Biol.* **13**, 30–39 (2011).

11. Xu, Y. *et al.* DNAJC5 facilitates USP19-dependent unconventional secretion of misfolded cytosolic proteins. *Cell Discov.* **4**, 11 (2018).

12. Patel, P., Prescott, G. R., Burgoyne, R. D., Lian, L.-Y. & Morgan, A. Phosphorylation of Cysteine String Protein Triggers a Major Conformational Switch. *Structure* **24**, 1380–1386 (2016).

13. Luebben, A. V. *et al.* Cln5 represents a new type of cysteine-based *S* -depalmitoylase linked to neurodegeneration. *Sci. Adv.* **8**, eabj8633 (2022).

14. Medoh, U. N. *et al.* The Batten disease gene product CLN5 is the lysosomal bis(monoacylglycero)phosphate synthase. *Science* **381**, 1182–1189 (2023).

15. Bulfon, D. *et al.* Functionally overlapping intra- and extralysosomal pathways promote bis(monoacylglycero)phosphate synthesis in mammalian cells. *Nat. Commun.* **15**, 9937 (2024).

16. Bajaj, L. *et al.* A CLN6-CLN8 complex recruits lysosomal enzymes at the ER for Golgi transfer. *J. Clin. Invest.* 10.1172/JCI130955 (2020) doi:10.1172/JCI130955.

17. Siintola, E. *et al.* The Novel Neuronal Ceroid Lipofuscinosis Gene MFSD8 Encodes a Putative Lysosomal Transporter. *Am. J. Hum. Genet.* **81**, 136–146 (2007).

18. Wang, Y. *et al.* CLN7 is an organellar chloride channel regulating lysosomal function. *Sci. Adv.* **7**, eabj9608 (2021).

19. Sheokand, P. K. *et al.* TRAM-LAG1-CLN8 family proteins are acyltransferases regulating phospholipid composition. *Sci. Adv.* **11**, eadr3723 (2025).

20. Sheokand, P. K. *et al.* The Batten disease protein CLN8 is a stereospecific acyltransferase in bis(monoacylglycero)phosphate biosynthesis. *Nat. Cell Biol.* https://doi.org/10.1038/s41556-026-02061-0 (2026) doi:10.1038/s41556-026-02061-0.

21. Breithofer, J. *et al.* Batten disease protein CLN8 enables a non-canonical phospholipid synthesis pathway. *Nat. Cell Biol.* https://doi.org/10.1038/s41556-026-02059-8 (2026) doi:10.1038/s41556-026-02059-8.

22. Conner, G. E. & Richo, G. Isolation and characterization of a stable activation intermediate of the lysosomal aspartyl protease cathepsin D. *Biochemistry* **31**, 1142–1147 (1992).

23. Siintola, E. Cathepsin D deficiency underlies congenital human neuronal ceroid-lipofuscinosis. *Brain* **129**, 1438–1445 (2006).

24. Lee, A. Y., Gulnik, S. V. & Erickson, J. W. Conformational switching in an aspartic proteinase. *Nat. Struct. Biol.* **5**, 866–871 (1998).

25. Beel, S. *et al.* Progranulin functions as a cathepsin D chaperone to stimulate axonal outgrowth in vivo. *Hum. Mol. Genet.* **26**, 2850–2863 (2017).

26. Butler, V. J. *et al.* Progranulin Stimulates the In Vitro Maturation of Pro-Cathepsin D at Acidic pH. *J. Mol. Biol.* **431**, 1038–1047 (2019).

27. Srivastava, D. B. et al. Sortilin-PGRN peptide complex. Protein Data Bank https://doi.org/10.2210/pdb**8T8S**/pdb (2023).

28. Van Veen, S. *et al.* ATP13A2 deficiency disrupts lysosomal polyamine export. *Nature* **578**, 419–424 (2020).

29. Chen, X. *et al.* Cryo-EM structures and transport mechanism of human P5B type ATPase ATP13A2. *Cell Discov.* **7**, 106 (2021).

30. Wang, B. *et al.* Human Cathepsin F. *J. Biol. Chem.* **273**, 32000–32008 (1998).

31. Peters, J. *et al.* Lysosomal integral membrane protein type-2 (LIMP-2/SCARB2) is a substrate of cathepsin-F, a cysteine protease mutated in type-B-Kufs-disease. *Biochem. Biophys. Res. Commun.* **457**, 334–340 (2015).

32. Tang, C.-H. *et al.* Murine Cathepsin F Deficiency Causes Neuronal Lipofuscinosis and Late-Onset Neurological Disease. *Mol. Cell. Biol.* **26**, 2309–2316 (2006).

33. Somoza, J. R., Palmer, J. T. & Ho, J. D. The Crystal Structure of Human Cathepsin F and Its Implications for the Development of Novel Immunomodulators. *J. Mol. Biol.* **322**, 559–568 (2002).

34. Metz, K. A. et al. KCTD7 deficiency defines a distinct neurodegenerative disorder with a conserved autophagy-lysosome defect. *Ann. Neurol.* **84**, 766–780 (2018).

35. Wang, Y. et al. KCTD7 mutations impair the trafficking of lysosomal enzymes through CLN5 accumulation to cause neuronal ceroid lipofuscinoses. *Sci. Adv.* **8**, eabm5578 (2022).

36. Sharma, J. et al. Calpain activity is negatively regulated by a KCTD7–Cullin-3 complex via non-degradative ubiquitination. *Cell Discov.* **9**, 32 (2023).

37. Jiang, W., Wang, W., Kong, Y. & Zheng, S. Structural basis for the ubiquitination of G protein βγ subunits by KCTD5/Cullin3 E3 ligase. *Sci. Adv.* **9**, eadg8369 (2023).
